# Low Temperature and Long Photoperiod Coordinate Corm Development in Saffron through a Conserved FLOWERING LOCUS T Homolog

**DOI:** 10.64898/2026.12.03.771023

**Authors:** Joel Jose-Santhi, Diksha Kalia, Firdous Rasool Sheikh, Nirupma Kumari, Sonali Kumari Manhas, Sukriti Sukriti, Rajesh Kumar Singh

## Abstract

Saffron (*Crocus sativus* L.) is a sterile triploid geophytic spice crop that propagates exclusively through corms, which are essential for survival, vegetative growth, and flowering. Despite their critical role, the molecular and physiological mechanisms underlying corm formation and their regulation by environmental cues and source–sink dynamics remain poorly understood. In this study, we investigated the influence of photoperiod, thermo-period, and low temperature on corm development. Long photoperiod promoted earlier and better corm development, whereas shortened photoperiod delayed development and resulted in lesser size corm. Elevated temperatures during vegetative phase accelerated early senescence, reducing the duration of active carbon assimilation and consequently limiting corm biomass accumulation. Our results further highlight the pivotal role of the mother corm as the primary source supporting the initiation of the daughter corm, a process strongly enhanced by low-temperature-mediated hydrolysis and mobilization of stored starch reserves. Transcriptomic analyses comparing corm-promoting and non-promoting conditions revealed coordinated changes in carbohydrate metabolism, circadian regulation, sugar transport, and photoperiodic signaling. A FLOWERING LOCUS T homolog, CsatFT2, was identified and showed similarities to previously characterized FT proteins involved in underground storage organ development. Overexpression of *CsatFT2* in Arabidopsis partly rescued the delayed-flowering phenotype of *ft-1* mutants, suggesting that flowering promotion is not its primary function. Further virus induced gene silencing in saffron confirmed that knockdown of *CsatFT2* impaired corm formation. Together, these findings offer agro-technological insights into optimizing corm size, identify molecular targets for biotechnological manipulation, and contribute to a broader understanding of storage-organ formation in saffron and other monocots.

## Introduction

Saffron (*Crocus sativus* L.) is a high-value spice crop cultivated primarily for its dried stigmas and is characterized by a unique mode of vegetative propagation through underground storage organ corms. As a sterile triploid crop, saffron does not produce viable seeds, making corm production and multiplication the primary means of propagation (Ahrazem, Rubio-Moraga, Nebauer, Molina, & Gomez-Gomez, 2015). Corms are specialized underground storage organs (USOs) seen in monocot plants that accumulate carbohydrates and other reserves required for vegetative growth, survival, and development during unfavourable environmental conditions (Plunkert, Martínez-Gómez, Madrigal, Hernández, & Tribble, 2024). Corms confer an important fitness advantage by enabling plants to withstand seasonal temperature and drought extremes through the storage of resources during periods of abundance. These reserves support rapid vegetative regrowth and reproductive development when favourable conditions return, facilitating adaptation and persistence across diverse seasonal environments. Consequently, daughter corm formation and subsequent corm growth are critical determinants of propagation efficiency, plant establishment, and ultimately saffron yield. Corm size also strongly influences subsequent plant growth and flowering, highlighting the importance of understanding the mechanisms governing corm development (Pallotti, Renau-Morata, Cardone, Nebauer, Albiñana Palacios, Rivas-Sendra, Segui-Simarro, & Molina, 2024; Begoña Renau-Morata, Nebauer, Sánchez, & Molina, 2012). The development of corms involves a dynamic interplay between environmental sensing and internal resource allocation. Plants perceive external cues including day length, temperature, and nutrient availability and transduce these signals to modulate source-sink relationships. This environmental regulation determines when storage organ initiation occurs, how resources are partitioned between photosynthetic and storage tissues, and the ultimate capacity of USOs to accumulate reserves. The effectiveness of this coordinated response directly shapes plant survival during dormancy and subsequent reproductive success, establishing USO development as a critical fitness determinant in seasonal environments.

Corms are commonly replaced on an annual basis, and the new corm is produced either laterally from an axillary bud or apically from the shoot apical meristem. Their development involves coordinated processes of initiation, bulking, and maturation and is strongly influenced by environmental factors, particularly photoperiod and temperature (Jose-Santhi et al., 2024). In saffron, seasonal changes in temperature and day length are closely associated with shifts in vegetative growth, daughter corm formation, and corm maturation. However, despite the importance of these environmental cues, the molecular mechanisms through which external signals regulate daughter corm initiation and development remain largely unresolved. Current understanding of saffron corm development and corm as a storage organ in general is limited. While some studies have identified distinct meristems responsible for vascularization and corm enlargement in saffron (Pallotti, Renau-Morata, Cardone, Nebauer, Albiñana Palacios, Rivas-Sendra, Seguí-Simarro, & Molina, 2024), linking growth to phases of cell division, expansion, and carbohydrate allocation, the molecular triggers remain obscure. Similarly, (Jose-Santhi et al., 2024) identified transcriptome-based regulators of corm development, but field-based studies cannot distinguish developmental regulation from responses to environmental variation. It is known that suboptimal conditions, such as low light, impair starch storage, disrupt sucrose metabolism, and stunt daughter-corm growth, underscoring the system’s sensitivity to source-sink balance (Lehretz, Sonnewald, Hornyik, Corral, & Sonnewald, 2019; Yang et al., 2025) However, a significant knowledge gap exists in understanding how environmental signals are perceived and transduced into the developmental program that initiates corm formation.

In plants, the integration of environmental signals with developmental programs is mediated by interconnected signaling pathways. From a source-sink perspective, with particular emphasis on the source and source-derived signals, the formation of USOs is not merely a consequence of carbohydrate accumulation in sink tissues, but a tightly coordinated developmental process initiated and modulated by signals originating in the source leaves. Source leaves function as both metabolic factories and environmental sensors, integrating photoperiodic and thermal cues to regulate the production and export of photoassimilates as well as mobile developmental signals. Among these, FLOWERING LOCUS T (FT) is a well-established mobile signaling component that integrates photoperiodic and other environmental cues to regulate developmental transitions(Turnbull, 2011). Increasing evidence indicates that FT-like proteins have functions beyond flowering and can participate in the regulation of vegetative growth (André et al., 2022; Hsu et al., 2011) dormancy regulation (Z. Hu, Liao, & Ding, 2026) and storage organ formation (Khosa, Bellinazzo, Kamenetsky Goldstein, Macknight, & Immink, 2021). In potato (*Solanum tuberosum*), the FT homolog StSP6A acts as a major tuberigen (Navarro et al., 2011), and the protein is transported from leaves to stolon tips, where it promotes the transition of stolons into tubers, thereby linking photoperiodic signaling with storage-organ initiation. A related role of FT-like signaling has also been reported in onion (*Allium cepa*), where FT homologs are associated with the regulation of bulb formation in response to photoperiod. AcFT1 is induced under long-day conditions and promotes bulb formation, whereas AcFT4 has been associated with short-day responses and can negatively regulate bulbing under conditions unfavorable for bulb initiation (Lee, Baldwin, Kenel, McCallum, & Macknight, 2013b). Recently an FT homolog DpFT3a in *Dioscorea polystachya* (Chinese Yam) has be identified as a potential tuber inducing signal (Ried, Bolger, Riekötter, Sakai, & Epping, 2025). Thus, FT represents a potential molecular link between environmental signals and the development of specialized storage organs. Beyond FT proteins, source leaves also generate and export sugars (particularly sucrose), reactive oxygen species, microRNAs, and phytohormones (e.g., gibberellins, cytokinins) that collectively fine-tune sink strength, cell division, and storage metabolism in developing USOs. Thus, the source acts not only as a supplier of carbon but as a command centre that interprets environmental conditions and dispatches systemic instructions to determine when, where, and how underground storage organs develop a regulatory logic. This remains incompletely understood in saffron (Lee et al., 2013b; Lehretz et al., 2019; Park et al., 2022; Rodrigues et al., 2020).

In our preliminary observation, we characterized saffron corm development under natural field conditions by mapping the phenological stages of saffron against seasonal variations in photoperiod and mean temperature at Palampur (Supplementary Figure 1). The observed phenological pattern revealed a distinct seasonal progression, beginning with sprouting in October under shorter day lengths and moderate temperatures, followed by flowering and active vegetative growth during winter. The lowest temperatures and shortest day lengths were recorded during December and January, coinciding with maximum leaf growth. As day length and temperature gradually increased from January to March, plants transitioned into the corm development phase, followed by complete dormancy during the warmer summer months (April–June). However, under natural field conditions, it is difficult to disentangle the individual and interactive effects of environmental cues, particularly photoperiod and temperature, on corm development. Building on these observations, we investigated the environmental regulation of daughter-corm formation under contrasting photoperiod and temperature regimes. We further employed a transcriptomic approach to identify the molecular factors underlying this process and functionally characterized a putative gene involved in the environmental regulation of corm development in saffron. By linking seasonal environmental cues with the molecular machinery governing sugar metabolism, transport, and organ growth, this study provides new insights into the regulation of saffron corm formation. Our findings further support an environmentally responsive, FT-mediated signaling mechanism that integrates photoperiod and temperature cues to regulate daughter-corm development. Moreover, the study identifies several potential molecular targets for biotechnological strategies aimed at optimizing corm development and quality.

## Materials and Method

### Plant Material and Growth Conditions

Saffron (*Crocus sativus* L.) corms of significant size (weight > 10 g) were used in these experiments. Corms used in the study were obtained from CSIR-IHBT (Palampur, India) fields located at an altitude of 1400 m AMSL (Above Mean Sea Level) (32°6′29” N, 76°33′33″ E). Plants were grown in 4 conditions as follows in Percival Growth Chambers: Long Photoperiod (LP) (16L/8D - 12⁰C/8⁰C), Short Photoperiod (SP) (8L/16D - 12⁰C/8⁰C), Long Photoperiod High Temperature (LP-HT) (16L/8D - 22⁰C/18⁰C), Short Photoperiod High Temperature (SP-HT) (8L/16D - 22⁰C/18⁰C). Saffron corms were planted in November, with the first sampling performed at 45 days after planting (DAP). Subsequently, plants were uprooted at 15-day intervals to monitor and assess the initiation and development of daughter corms. Leaf length and daughter corm weight was measured at sampling times and data was used for plotting leaf and corm growth. For temperature incubation experiment, corms were incubated at 4 ⁰C and Room Temperature 22 ⁰C further referred to as RT for one month and transferred to LP (16L/8D – 12 ⁰C/8 ⁰C) with soil and without soil. Plants were observed and sampled at 0 DAp, 35 DAP, 55 DAP, 75 DAP. Samples from 10 plants were pooled for a single biological replicate and 3 biological replicates were used in this study.

### Glucose and Sucrose Estimation

Glucose and sucrose levels were quantified using a Glucose and Sucrose Colorimetric/Fluorometric Assay Kit (Sigma-Aldrich, MAK013), following the manufacturer’s instructions. Approximately 100 mg of fresh tissue was used for metabolite extraction. Glucose and sucrose contents were determined in mother corms at 35 DAP in the temperature pre-incubation experiment and in leaf samples collected from LP and SP conditions at different time points during a diurnal cycle at 75 DAP in the day-length experiment.

### CFDA Assay

A carboxyfluorescein diacetate (CFDA) stock solution (10 mg mL⁻¹ in acetone) was diluted 1:5 (v/v) with double-distilled water (ddH₂O). Mother corms were incubated at 4 °C or room temperature (22 °C) for one month. Subsequently, 500 μL of the diluted CFDA solution was injected into the basal region of each mother corm to trace assimilate transport, following the method described by (Mehdi et al., 2019). CFDA fluorescence was visualized using a Leica Stellaris 5 confocal laser scanning microscope, with excitation at 488 nm and emission detected within the 495–515 nm range.

### RNA extraction, library construction, and sequencing

Samples of leaves and daughter corms at 75 DAP were used for transcriptome analysis in conditions LP and SP as mentioned previously. Samples of mother corms and daughter corms at 35 DAP were used for transcriptome analysis for the effect of preincubation temperature experiment. Total RNA was isolated from the samples using the Spectrum Plant Total RNA Kit from Sigma-Aldrich. Total RNA was quantified on the NanoDrop™ One/OneC microvolume UV–Vis Spectrophotometer from Thermo Fisher Scientific. Library preparation was conducted using a TruSeq® Stranded Total RNA kit from Illumina #1503574. The final libraries were quantitated using a Qubit 4.0 fluorometer from Thermofisher #Q33238 with the DNA HS assay kit Thermofisher #Q32851, according to the manufacturer’s recommendations. Sequencing was done on the Illumina NovaSeq 6000 platform.

### Aligning with reference genome and differential expression analysis

High-quality reads were aligned to the *Crocus sativus*. L reference genome (Z. Xu et al., 2024) using HISAT2 (v2.2.1). Gene expression was quantified with featureCounts, part of the Subread package (Liao, Smyth, & Shi, 2013, 2014). The resulting count matrix was normalized with DESeq2 (v1.50.2) to adjust for sequencing depth and technical variation. Differentially expressed genes were defined as those with a log₂ fold-change greater than 1 or less than −1 and a p-Value below 0.05.

### GO and KEGG enrichment analysis

The annotated differentially expressed genes (DEGs) were used for functional enrichment analysis against the corresponding background gene set. Gene Ontology (GO) enrichment analysis was performed to identify significantly enriched Gene Ontology terms, with the analysis focused on Biological Process (BP). Kyoto Encyclopedia of Genes and Genomes (KEGG) enrichment analysis was performed using plant-specific KEGG pathways to identify pathways associated with the DEGs. The Benjamini–Hochberg method was used for multiple-testing correction, and terms/pathways with an adjusted *P*-value ≤ 0.05 were considered significantly enriched. The top 10 enriched GO Biological Process terms and KEGG pathways were selected for visualization using bubble plots, where gene ratio was represented on the x-axis, DEG number by bubble size, and statistical significance by colour.

### Quantitative Real-Time PCR

Real-time PCR was done to quantify the expression of *CsatFT2* using on Bio-Rad CFX Opus 96 Real-Time PCR System. The PCR conditions were as follows: 10 min at 95°C, followed by 40 cycles of 15 s at 95°C, 15 s at 55°C, and 30 s at 72°C. *CsatTUBIULIN* was used as the reference gene. Relative gene expression values were calculated relative to the reference gene expression values by using 2−^ΔΔ^Ct method (Livak & Schmittgen, 2001).

### Sequence and Phylogenetic Analysis of the PEBP Family Genes

Multiple sequence analysis of FT-like proteins was carried out using ClustalW, phylogenetic reconstructions were performed using the function “build” of ETE3 3.1.3 (Huerta-Cepas, Serra, & Bork, 2016) as implemented on the GenomeNet (https://www.genome.jp/tools/ete/).and visualised using iTOL v7.

### Generation and Characterization of CsatFT2 Overexpression Lines in the Arabidopsis ft-1 Mutant

Full length coding sequence of CsatFT2 was initially cloned into the pENTR entry vector using Gateway® cloning technology. Subsequently, LR recombination was performed to transfer the CDS into the destination vectors pK2GW7 (for overexpression analysis), under the control of the Cauliflower Mosaic Virus (CaMV) 35S promoter. The final recombinant plasmids were introduced into *ft-1* mutant of *Arabidopsis thaliana* via *Agrobacterium tumefaciens* strain GV3101 using the floral dip transformation method. Transgenic seeds were harvested individually and screened based on the appropriate selection marker. Homozygous T3 lines were identified and used for further phenotypic characterization.

### Virus-induced gene silencing (VIGS)

Virus-induced gene silencing (VIGS) was performed following the protocol established in the laboratory (Kalia, Jose-Santhi, Sheikh, Singh, & Singh, 2024). A 300-bp gene-specific fragment of *CsatFT2*, flanked by XbaI and SacI restriction sites, was amplified and cloned into the pTRV2 vector to generate the VIGS construct. *Agrobacterium*-mediated infiltration was performed on mother corms prior to planting and on leaves following sprouting, as previously described (Kalia et al., 2024). The efficiency of gene silencing was confirmed by quantifying *CsatFT2* transcript levels using reverse transcription quantitative PCR (RT-qPCR).

### Statistical analyses

All statistical analyses were conducted using GraphPad Prism version 10 for Windows (GraphPad Software, Boston, MA, USA; www.graphpad.com). One-way ANOVA followed by Tukey’s Honest Significant Difference (HSD) test was applied for multiple comparisons. Statistically significant differences between groups at p < 0.05 are indicated by different letters, as determined by Compact Letter Display (CLD).

## Results

### Long Photoperiod promotes early and better corm development in saffron

To elucidate the influence of photoperiod on saffron corm development, particularly under moderate temperature conditions, corms of uniform size > 10g and physiological age were cultivated under controlled Long Photoperiod (LP; 16 h light/8 h dark) and Short Photoperiod (SP; 8 h light/16 h dark) photoperiods at moderate temperatures (12 °C during the day and 8 °C during the night). Plants grown under LP exhibited significantly earlier daughter corm initiation and enlargement than those grown under SP (Figure 1A, B). Visible corm development was observed as early as 60 DAP under LP, whereas comparable corm development was not evident until 90 DAP under SP (Figure 1A). The difference in corm development became progressively more pronounced with increasing DAP.

**Figure 1.**
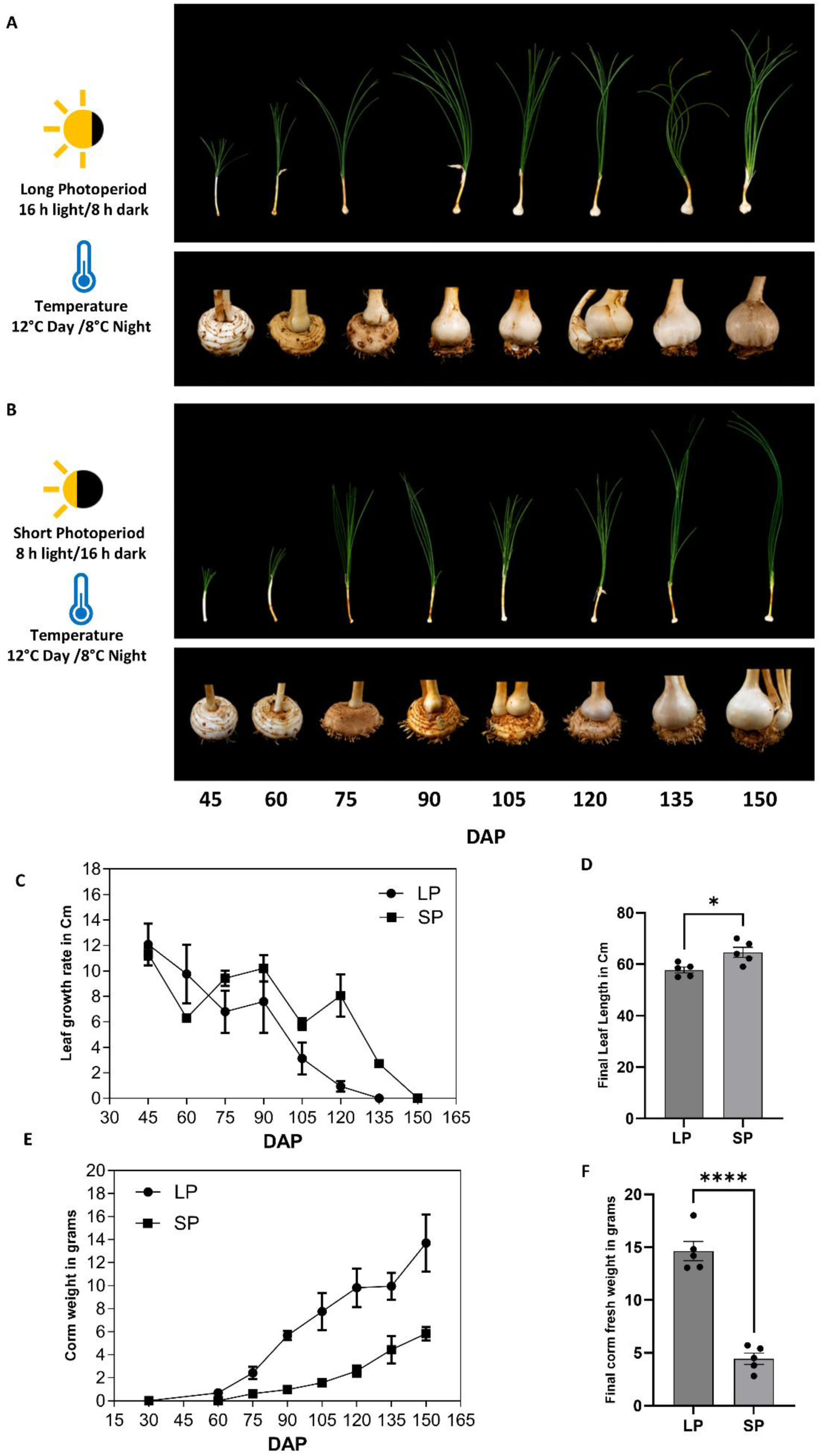
Effect of photoperiod on vegetative growth and corm development in saffron. **(A)** Phenotypic progression of saffron plants grown under long-photoperiod (LP; 16 h light/8 h dark) and **(B)** short-photoperiod (SP; 8 h light/16 h dark) conditions from 45 to 150 days after planting (DAP), temperature conditions as kept for both experiments are 12°C Day temperature and 8°C Night temperature. Plants grown under LP show accelerated leaf elongation and corm enlargement compared to SP-grown plants. Scale bars = 2 cm. **(C)** Changes in average leaf length over time under LP and SP conditions. **(D)** Comparison of final leaf length and corm dry weight at 150 DAP under both conditions. **(E)** Progressive increase in corm dry weight under LP and SP conditions, showing faster storage organ development under LP. **(F)** Final corm weight of corms harvested after complete senescence. Data represent mean ± SEM (n = 5). Asterisks indicate statistically significant differences (p < 0.05, Student’s t-test).

Corm initiation coincided with a reduction in leaf growth rate under both photoperiods (Figure 1C). However, LP plants showed earlier cessation of leaf growth, whereas SP plants maintained vegetative growth for a longer period and consequently developed longer leaves (Figure 1D and Supplementary Figure 2A and B). Consistent with earlier corm initiation, the corm growth rate was significantly higher under LP than under SP (Figure 1E). At harvest, SP plants produced significantly smaller corms than LP plants (Figure 1F), with many corms failing to reach the minimum weight threshold (>8 g) generally associated with floral competence. These results demonstrate that, under moderate temperature conditions, LP promotes an earlier transition from vegetative growth to daughter corm development and supports greater corm biomass accumulation than SP.

### High temperature during the vegetative phase accelerated leaf senescence and reduced plant growth and corm weight, irrespective of photoperiod

As corm development in field-grown saffron coincides with increasing ambient temperatures, we next investigated the interaction between temperature and photoperiod by evaluating corm development under elevated temperature conditions (22 °C during the day and 18 °C during the night) under both LP and SP. Under elevated temperature, LP-HT plants retained the early corm developmental response characteristic of LP plants under moderate temperature conditions. However, LP-HT plants exhibited accelerated leaf senescence and earlier corm maturation, as indicated by the development of corm tunics at 135 DAP (Figure 2A), whereas tunic formation was not observed in LP plants under moderate temperature conditions even at 150 DAP (Figure 1A).

**Figure 2.**
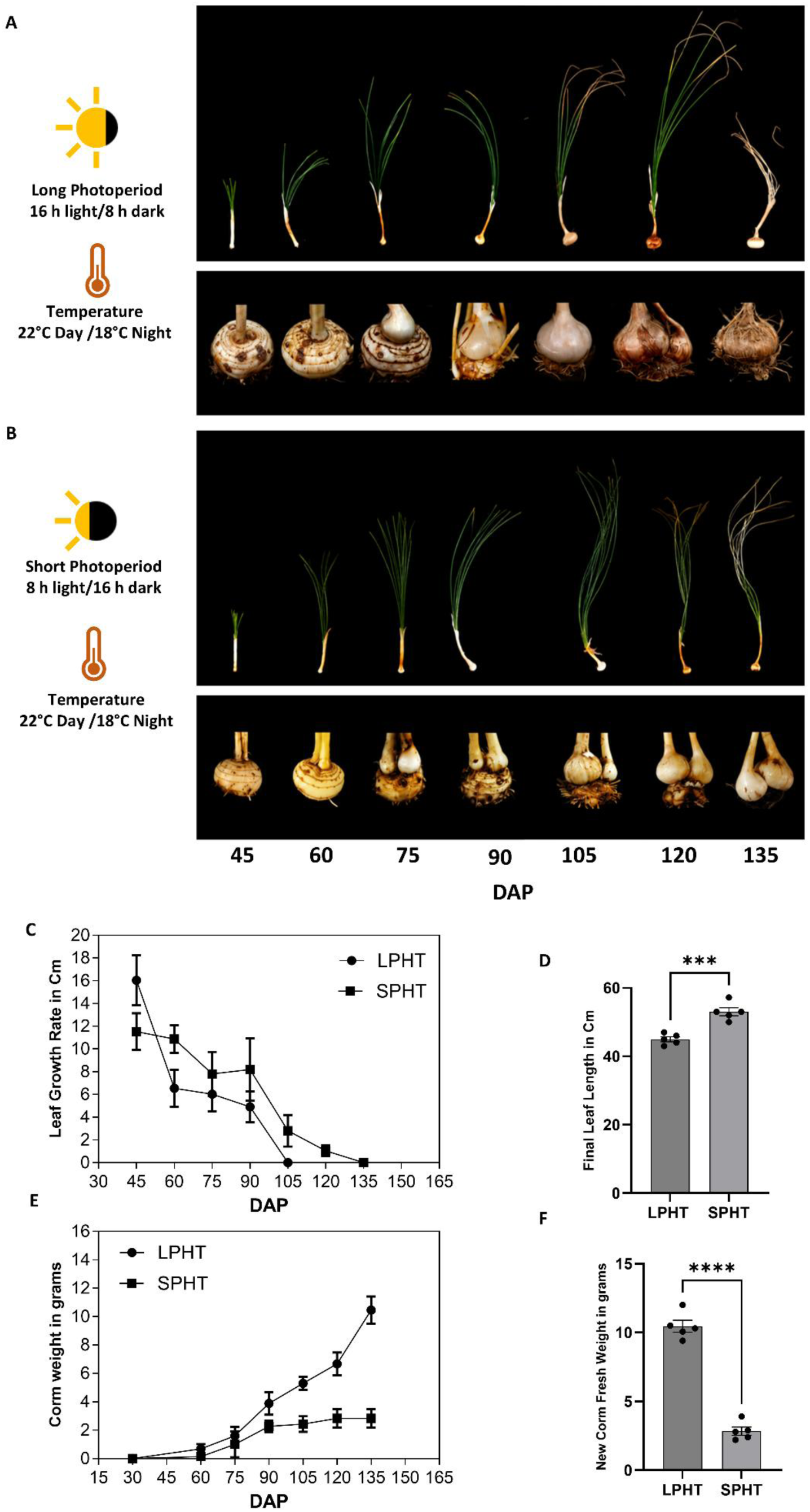
Effect of Elevated Temperature on vegetative growth and corm development in saffron. **(A)** Phenotypic progression of saffron plants grown under long-photoperiod high temperature (LPHT; 16 h light/8 h dark) and **(B)** short-photoperiod high temperature (SPHT; 8 h light/16 h dark) conditions from 45 to 150 days after planting (DAP), temperature conditions as kept for both experiments are 22°C Day temperature and 18°C Night temperature. Plants grown under LP show accelerated leaf elongation and corm enlargement compared to SP-grown plants. Scale bars = 2 cm. **(C)** Changes in average leaf length over time under LPHT and SPHT conditions. **(D)** Comparison of final leaf length and corm dry weight at 150 DAP under both conditions. **(E)** Progressive increase in corm dry weight under LPHT and SPHT conditions, showing faster storage organ development under LPHT. **(F)** Final corm weight of corms harvested after complete senescence. Data represent mean ± SEM (n = 5). Asterisks indicate statistically significant differences (p < 0.05, Student’s t-test).

SP-HT plants showed delayed corm development compared with LP-HT plants (Figure 2B). Nevertheless, similar to LP-HT plants, SP-HT plants exhibited earlier cessation of leaf growth and accelerated leaf senescence compared with SP plants under moderate temperature conditions (Figure 2B and Supplementary Figure 3). Leaf growth rate was reduced under elevated temperature, resulting in earlier cessation of leaf growth (Figure 2C). Consequently, plants grown under elevated temperature developed shorter leaves than their corresponding LP and SP plants under moderate temperature conditions (Figure 2D). Despite the overall reduction in vegetative growth at elevated temperature, SP-HT plants maintained greater leaf growth and produced longer leaves than LP-HT plants (Figure 2C, D).

Elevated temperature also negatively affected corm growth and final corm biomass. Corm growth rate was reduced under both LP-HT and SP-HT conditions compared with their respective moderate-temperature treatments (Figure 2E), resulting in lower final corm weights at harvest (Figure 2F). However, consistent with the response observed under moderate temperature conditions, LP-HT plants still produced larger corms than SP-HT plants. Together, these results indicate that elevated temperature accelerates developmental progression, including leaf senescence and corm maturation, but restricts overall vegetative growth and corm biomass accumulation. Photoperiod nevertheless remains an important determinant of corm development, with LP promoting corm development more effectively than SP even under elevated temperature conditions.

### Cold treatment of mother corms accelerated daughter-corm initiation by promoting stored sugar catabolism and remobilization

Our experiments indicated that both long photoperiods and low temperatures during the vegetative phase promoted corm development. However, daughter-corm formation occurred under all tested conditions, suggesting that photoperiod, although an important regulatory factor, is not the sole determinant of corm development. To identify additional environmental cues, we revisited our field observations and examined the relationship between seasonal temperature, photoperiod, and corm development. This analysis revealed that mother corms experience a prolonged period of low temperature during winter prior to the onset of daughter-corm development, suggesting that cold exposure may contribute to the initiation of corm formation.

To investigate this possibility, mother corms were subjected to a winter-mimicking low-temperature treatment at 4°C before planting (Figure 3A). Cold-pretreated corms-initiated daughter-corm development significantly earlier than untreated controls maintained at room temperature (22°C) (Figure 3B). Daughter-corm initiation was detected as early as 35 DAP in cold-treated corms, compared with approximately 75 DAP in the controls. In addition, cold pretreatment resulted in the formation of larger daughter corms (Figure 3C), indicating that exposure to low temperature not only accelerated initiation but also promoted subsequent corm growth.

**Figure 3.**
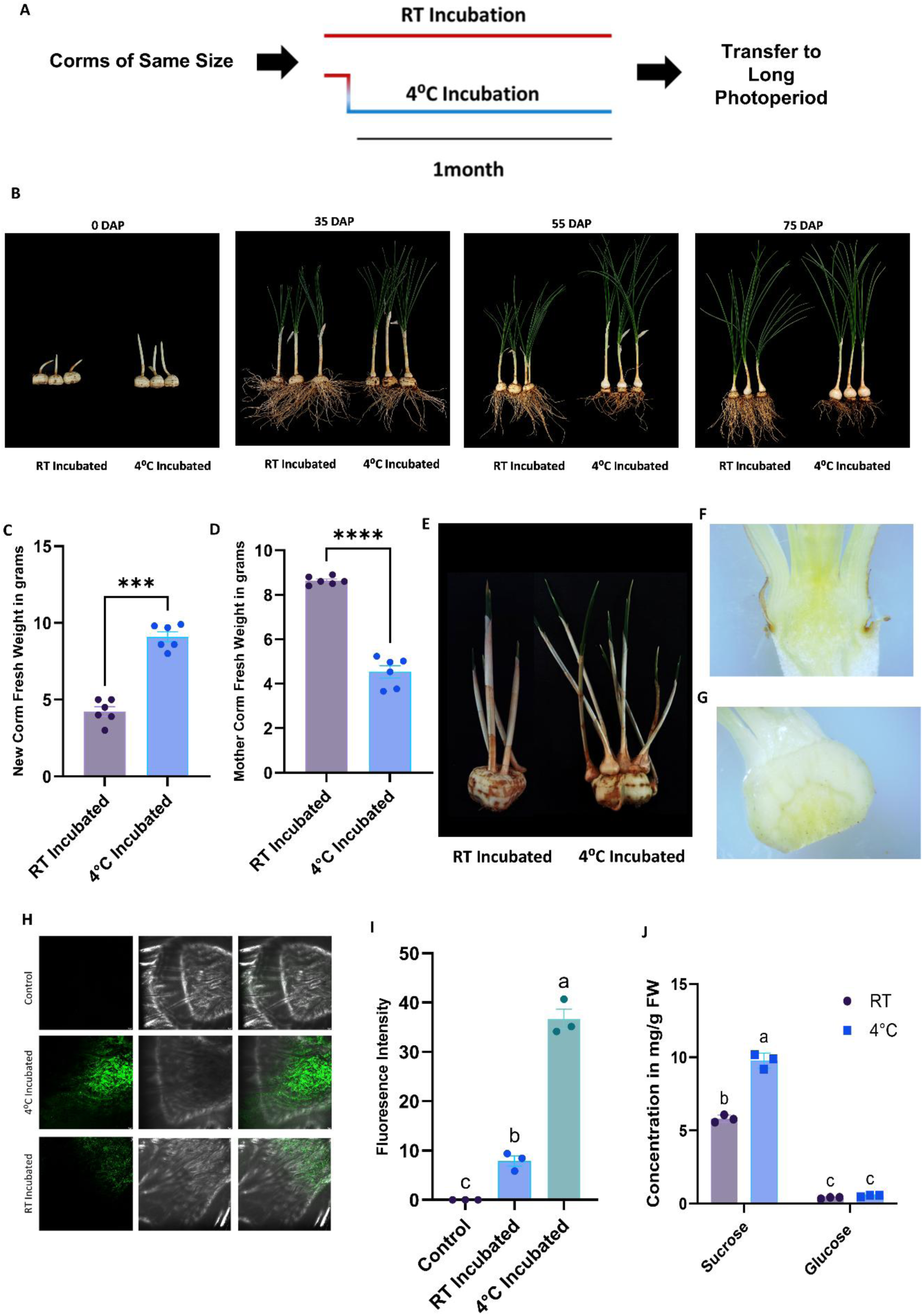
Effect of cold incubation of mother corms on daughter corm development in saffron. **(A)** Schematic representation of the incubation experiment. Mother corms of comparable size were incubated either at room temperature (RT; 22°C) or at 4°C and subsequently transferred to soil and maintained under long-day (LD) conditions. **(B)** Phenotypic progression of saffron plants following incubation at RT (22°C) or 4°C, showing accelerated daughter corm development in plants derived from 4°C-incubated mother corms. **(C)** Fresh weight of daughter corms and **(D)** Fresh weight of mother corms following RT and 4°C incubation. **(E)** Phenotype of RT- and 4°C-incubated mother corms maintained without soil under dark conditions, showing accelerated daughter corm development following cold incubation. **(F)** Longitudinal section of the apical bud region of an RT-incubated mother corm. **(G)** Longitudinal section of the apical bud region of a 4°C-incubated mother corm. **(H)** CFDA mobility assay in mother corms following incubation at RT and 4°C, showing enhanced dye mobility following cold incubation. **(I)** Quantification of CFDA mobility. Data are presented as mean ± SEM (n = 3). **(J)** Concentration of Sucrose and Glucose in RT and 4°C Incubated mother corm. Asterisks indicate statistically significant differences (*p* < 0.05, Student’s *t*-test). Different lowercase letters indicate statistically significant differences among treatments based on one-way ANOVA followed by Tukey’s post-hoc test.

Notably, cold-pretreated corms were capable of initiating daughter corms even under soilless conditions, whereas untreated corms failed to produce daughter corms under the same conditions (Figure 3E). Consistent with this accelerated developmental response, visible swelling at the site of daughter-corm initiation occurred earlier in cold-treated corms (Figure 3G) than in room-temperature controls (Figure 3F). A pronounced depletion of the mother corm was also observed following cold treatment (Figure 3D), suggesting that stored reserves were mobilized to support daughter-corm initiation.

To examine whether assimilates were translocated from the mother corm to the developing daughter corm, CFDA, a fluorescent tracer commonly used to monitor phloem-associated assimilate movement, was applied to the basal region of mother corms (Supplementary Figure 4). Following cold treatment, fluorescence was detected at the sites of daughter-corm initiation, providing evidence of enhanced assimilate movement from the mother corm toward developing daughter corms (Figure 3H and I). Consistent with this observation, soluble sugar levels, including sucrose, increased in cold-treated mother corms (Figure 3J). Together, these results suggest that cold exposure promotes daughter-corm initiation by promoting the conversion of stored carbohydrate reserves into sucrose and facilitating its subsequent translocation to developing sink tissues.

### Plants grown under long photoperiod accumulated more sugars in leaves

As evident from our previous experimentation that LP grown plants exhibited early and better corm development than SP, we next investigated the photosynthetic performance under LP and SP conditions at 75DAP. Under both LP and SP, saffron plants exhibited comparable photosynthetic performance, as evidenced by similar chlorophyll fluorescence and uniform photosynthetic activity across leaves in both treatments (Supplementary Figure 5A). The results were further confirmed by similar Fv/Fm values (Supplementary Figure 5B) and QY Max (Supplementary Figure 5C), indicating no significant impairment of photosystem II efficiency under SP conditions. Further, sucrose and glucose were estimated in leaves throughout the 24hr cycle after interval of every 3hrs. Despite this functional stability, diurnal sugar dynamics revealed distinct metabolic responses: sucrose accumulated to higher levels during the day in LP-grown leaves, while glucose showed greater accumulation under SP (Supplementary Figure 5 D, E). Total soluble sugar content (sucrose + glucose) was significantly higher in LP leaves compared to SP (Supplementary Figure 5F), suggesting that while photosynthetic capacity remains stable under reduced photoperiod, carbon partitioning and sugar metabolism are differentially regulated, potentially reflecting altered sink-source balance or carbohydrate utilization strategies under SP.

### Overview of Transcriptional Dynamics under Corm-Promoting and Non-Promoting Conditions

Long photoperiods promoted earlier and enhanced corm development, suggesting that photoperiod-derived signals regulate corm formation in saffron. To identify the underlying molecular responses, transcriptome profiling was performed on leaf (source) and daughter corm (sink) tissues collected at 60 DAP, when early corm development was evident under LP but not SP conditions. Principal Component Analysis (PCA) revealed clear separation based on tissue type and photoperiod. Principal Component (PC1) explained 97% of the total variance and primarily separated leaf and daughter corm samples, whereas PC2 accounted for 3% of the variance and further distinguished LP and SP treatments within each tissue type (Figure 4A). The tight clustering of biological replicates indicated consistent transcriptional profiles, highlighting tissue identity as the major source of variation with an additional photoperiod-dependent effect.

**Figure 4.**
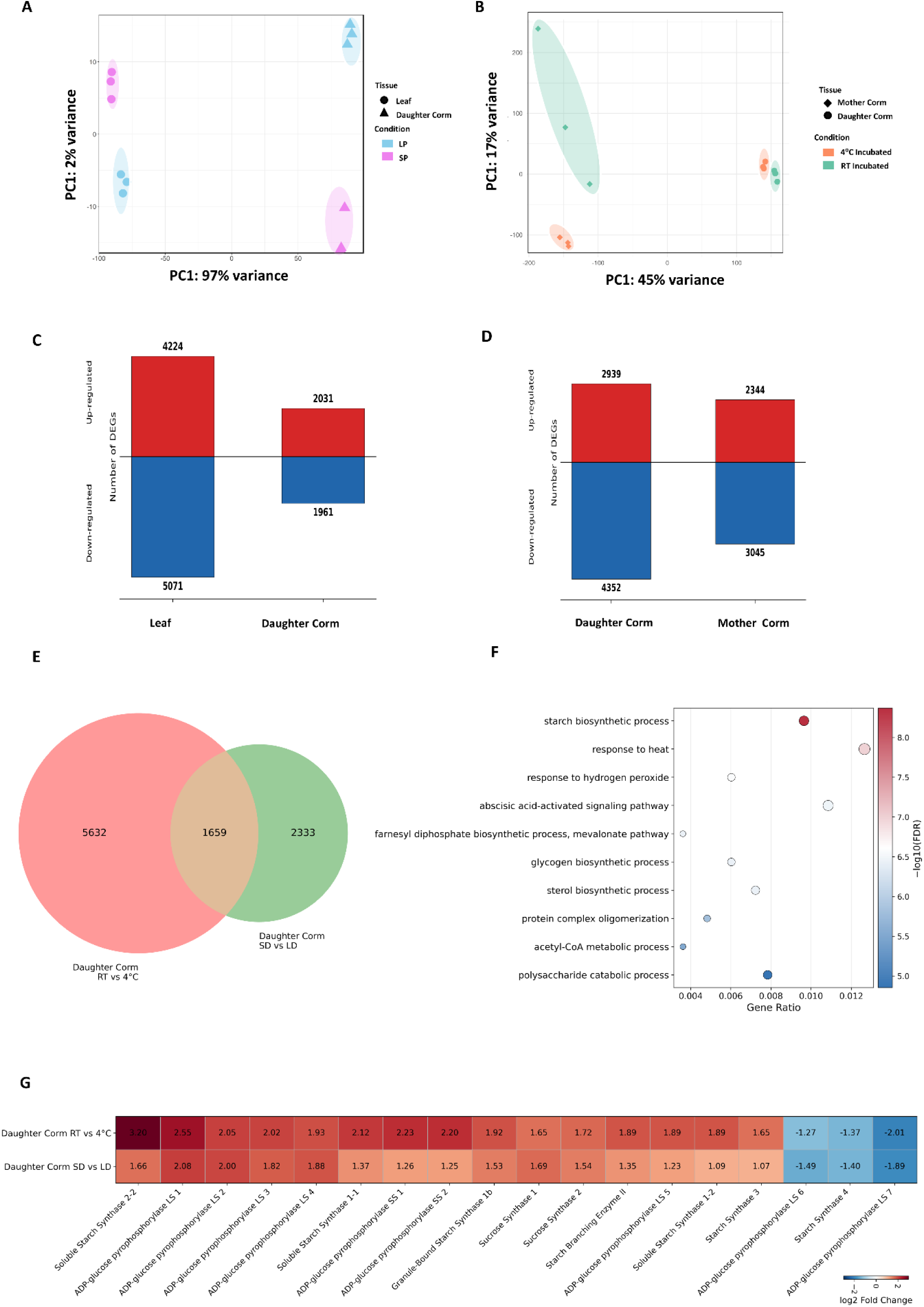
Overview of Transcriptomic analysis of saffron corm development under photoperiod and temperature treatments with identification of sink specific genes. **(A)** Principal component analysis (PCA) of transcriptomic profiles from leaf and daughter corm tissues under short photoperiod (SP) and long photoperiod (LP) conditions. PC1 and PC2 explain 97% and 2% of the total variance, respectively. **(B)** PCA of daughter and mother corm transcriptomes following room-temperature ^2^ and 4°C incubation treatments. PC1 and PC2 explain 45% and 17% of the total variance, respectively. **(C)** Numbers of upregulated (red) and downregulated (blue) differentially expressed genes (DEGs) identified in leaf and daughter corm tissues between SP and LP conditions. **(D)** Numbers of upregulated (red) and downregulated (blue) DEGs identified in daughter and mother corms following RT versus 4°C incubation. **(E)** Venn diagram showing the overlap between DEGs identified in daughter corms under RT versus 4°C incubation and SP versus LP conditions. **(F)** Gene Ontology (GO) enrichment analysis of the common DEGs identified in both comparisons. Dot size represents the number of genes, colour represents statistical significance (−log10 adjusted P-value), and the x-axis represents the gene ratio. **(G)** Heatmap showing the expression patterns of selected genes associated with starch metabolism, carbohydrate metabolism in daughter corms under RT versus 4°C incubation and SP versus LP conditions. Values represent log₂ fold change (log₂FC). Red and blue indicate relatively higher and lower transcript abundance, respectively.

Similarly, low-temperature pre-incubation of mother corms promoted earlier daughter corm development. To investigate the associated molecular responses, mother corms were pre-incubated at 4°C or room temperature (RT; 22°C), planted under identical conditions, and mother corms (source) and developing daughter corms (sink) were harvested at 35 DAP for transcriptome profiling. PCA showed clear separation according to tissue type and temperature treatment. PC1 and PC2 explained 45% and 17.7% of the total variance, respectively, accounting for 62.7% of the overall variation (Figure 4B). Mother and daughter corms formed distinct clusters, confirming tissue identity as the major contributor to transcriptional variation. Within daughter corms, the 4°C- and RT-derived samples were clearly separated, particularly along PC2, indicating a strong influence of mother-corm pre-incubation temperature on daughter corm transcription. Daughter corm samples showed comparatively closer clustering between treatments. Overall, the PCA demonstrates that tissue developmental status was the dominant source of transcriptional variation, while temperature pre-incubation exerted a pronounced effect on the transcriptome of mother corm.

Transcriptome analysis revealed extensive differential gene expression in response to both photoperiod and temperature treatments (Figure 4C, D). Under LP versus SP conditions, 4,224 genes were up-regulated and 5,071 were down-regulated in leaf (Supplementary Table 2), while 2,031 genes were up-regulated and 1,961 were down-regulated in daughter corms (Figure 4C, Supplementary Figure 6 and Supplementary Table 3). Following temperature pre-incubation of mother corms, comparison of daughter corms derived from 4°C- and RT-treated mother corms identified 2,939 up-regulated and 4,352 down-regulated genes (Supplementary Table 4). In mother corms, 2,344 genes were up-regulated and 3,045 were down-regulated (Figure 4D, Supplementary Figure 7 and Supplementary Table 5). These results indicate extensive and tissue-specific transcriptional reprogramming in response to photoperiod and temperature, potentially contributing to the regulation of early corm development.

### Specific molecular regulators of sink strength primarily consist of components involved in starch and sugar metabolism

To identify daughter corm specific genes, DEGs of daughter corms from both the conditions were analysed. The overlap analysis revealed 1,659 common DEGs between daughter corms subjected to different mother-corm pre-incubation temperatures (RT vs 4°C) and daughter corms developed under different photoperiods (SP vs LP) (Figure 4E and Supplementary table 6). In addition, 5,632 and 2,333 genes were uniquely identified in the temperature- and photoperiod-responsive datasets, respectively (Figure 4E and Supplementary table 6). GO enrichment analysis of the common DEGs revealed significant enrichment of processes associated with starch biosynthetic process, response to heat, response to hydrogen peroxide, abscisic acid activated signalling etc (Figure 4F).

Notably, several genes involved in starch metabolism were commonly up-regulated under both temperature and photoperiod treatments (Figure 4G and Supplementary Figure 8). These included *Sucrose Synthase (SuSy)*, *Invertase*, *Soluble Starch Synthase (SS)*, *ADP-glucose pyrophosphorylase (APG), Granule-Bound Starch Synthase (GBSS),* and *Starch Branching Enzyme (SBE)* (Dreyer, Gomez-Porras, & Riedelsberger), with log₂FC values generally ranging from 1.07 to 3.20. The shared induction of sucrose catabolic and multiple starch biosynthetic genes suggests that enhanced carbohydrate storage and starch biosynthesis represent a common molecular response associated with early daughter corm development. Sink specific sugar transporter genes homologs namely SWEET14 were also highly upregulated in cold treated daughter corms (Supplementary Figure 9).

### Functional Enrichment and Transcriptional Reprogramming of Source Tissues During Photoperiod- and Temperature-Mediated Corm Development

To investigate the molecular processes associated with environmental regulation of saffron corm development, we performed GO and KEGG enrichment analyses of DEGs identified from leaf tissues under SP and LP and from mother corms subjected to room temperature (22°C) and low-temperature (4°C) incubation.

In leaf tissues, GO enrichment analysis of the SP versus LP comparison identified several biological processes associated with developmental and hormonal regulation (Figure 5A). The most strongly enriched processes included regulation of flower development, regulation of monopolar cell growth, glucan metabolic process, regulation of auxin biosynthetic process, negative regulation of cell proliferation, and regulation of gibberellic acid-mediated signalling. Additional enriched categories included short-day photoperiodism and flowering, xyloglucan metabolism, cell wall biogenesis and response to osmotic stress. These results indicate that changes in photoperiod are accompanied by coordinated modulation of flowering-related pathways, phytohormone metabolism and signalling, cell-wall dynamics, and carbohydrate metabolism. KEGG analysis further supported the involvement of metabolic and signalling pathways in the response to photoperiod (Figure 5B). metabolism, pentose and glucuronate interconversions, fructose and mannose metabolism, and sesquiterpenoid and triterpenoid biosynthesis.

**Figure 5.**
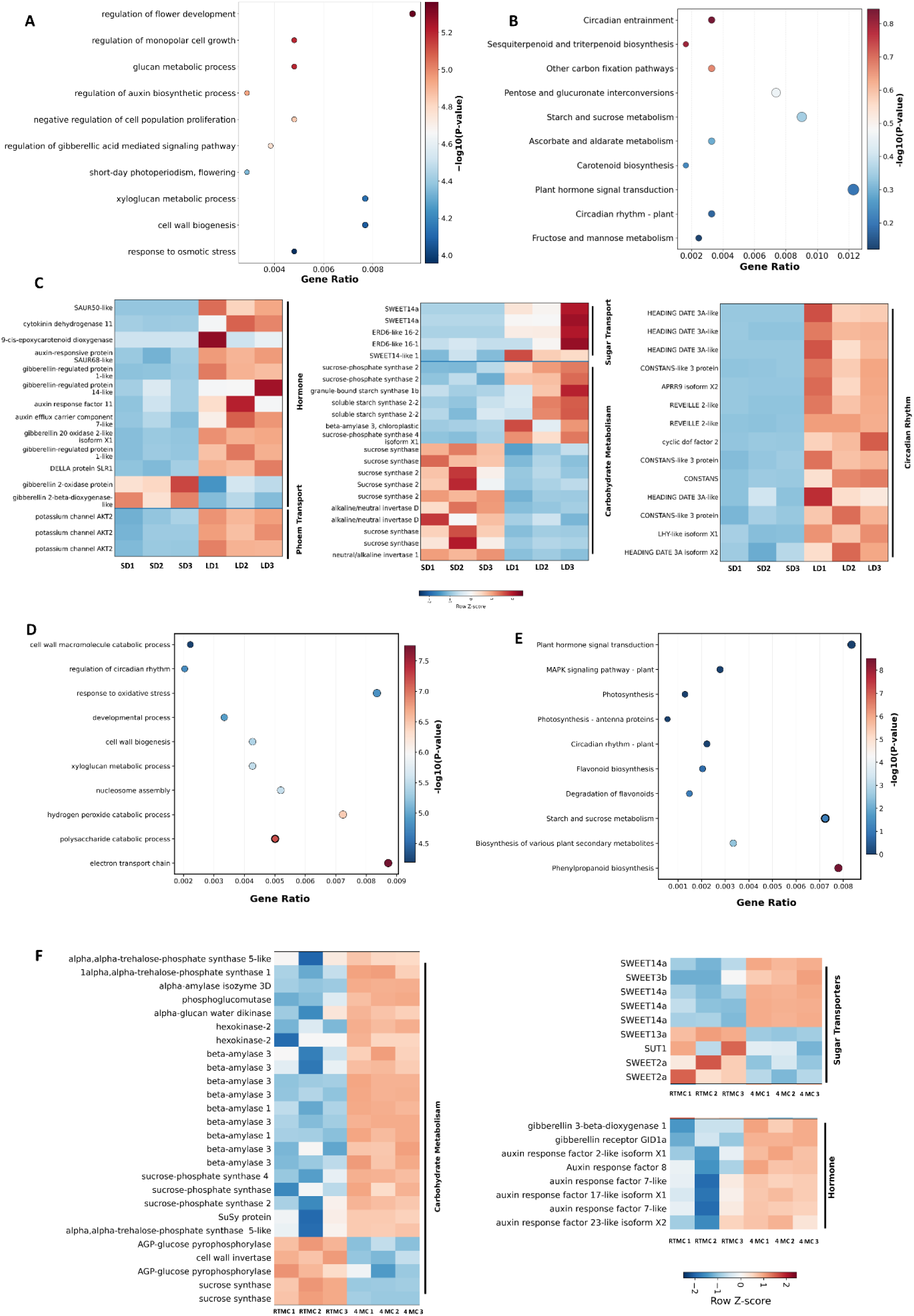
Functional enrichment and expression profiling of genes associated with photoperiod- and temperature-mediated corm development in Leaf and Mother Corms. **(A)** Gene Ontology (GO) biological process enrichment analysis of differentially expressed genes identified under SP versus LP conditions. Dot size represents the number of genes, while colour indicates statistical significance (−log₁₀ P-value); the x-axis represents the gene ratio. **(B)** KEGG pathway enrichment analysis of DEGs under SP versus LP conditions. Dot size represents gene number and colour indicates −log₁₀(P-value). **(C)** Heatmaps showing the expression patterns of selected genes involved in phytohormone metabolism/signalling, carbohydrate metabolism and circadian rhythm across SP and LP samples. Expression values are presented as row-scaled Z-scores, with blue and red indicating relatively lower and higher transcript abundance, respectively. **(D)** GO biological process enrichment analysis of DEGs identified between the temperature incubation treatments. **(E)** KEGG pathway enrichment analysis of DEGs identified between the temperature incubation treatments. **(F)** Heatmaps showing the expression profiles of selected genes involved in carbohydrate metabolism, sugar transport and hormone-related pathways in mother corms subjected to RT and 4°C incubation. Expression values are represented as row-scaled Z-scores.

Enriched pathways included plant hormone signal transduction, starch and sucrose metabolism, circadian rhythm, carotenoid biosynthesis, ascorbate and aldarate Among these, plant hormone signal transduction and starch and sucrose metabolism were particularly prominent, suggesting that photoperiodic regulation of daughter corm development involves both hormonal signalling and changes in carbon metabolism. Under LP conditions, several genes associated with hormone metabolism and signalling displayed altered expression relative to SP plants, including genes related to auxin, gibberellin and cytokinin responses. *Small Auxin Up-Regulated RNA (SAUR) 50-like, auxin-responsive protein SAUR68-like, Auxin Efflux Carrier Component 7-like, Auxin Responsive Factor 11, Gibberellin-regulated proteins 1-like, GA20-oxidase 2, DELLA protein SLR1, 9 cis-epoxycarotenoid dioxygenase (NCED) and Cytokinin dehydrogenase 11* were upregulated in LP leaf (Figure 5C). While *Gibberellin 2-oxidase* was upregulated in SP leaf. Several Potassium channels AKT2 were upregulated in LP leaf suggesting probable increase in phloem transport. The sugar transporter group includes *Sugars Will Eventually Be Exported Transporter (SWEET)* (Fernie et al.) *14-Like, Early Response to Dehydration (ERD)6-like 16-2, ERD6-like 16-1, and SWEET1-like-1* exhibit enhanced expression under LP, indicating potential changes in sugar transport and redistribution between source and sink tissues. *Sucrose-Phosphate Synthase (SPS) 4, Soluble Starch Synthase (SS)*, *Granule-Bound Starch Synthase (GBSS)*, *beta-Amylase (BAM)* were up regulated in LP leaf indicating starch metabolism, and starch sugar interconversion while several *Sucrose Synthases*, and *Alkaline/Neutral Invertases* were up regulated in SP indicating enhanced sucrose cleavage/turnover which matches with the biochemical analysis.

In parallel, several genes associated with circadian regulation, including *HEADING DATE 3A (FT-like)*, *CONSTANS*-related genes, *CONSTANS-like 3, Arabidopsis Pseudo-Response Regulator (APRR) 9, REVEILLE-like 2, Late Elongated Hypocotyl (LHY)-like, and CYCLIC DOF FACTOR (CDF) 2* and other flowering-associated regulators, showed differential expression between SP and LP conditions. Collectively, these changes suggest that prolonged photoperiod alters the coordination between photoperiodic signalling, hormone responses and carbohydrate metabolism in leaves, potentially influencing carbon allocation toward developing daughter corms.

We next examined the transcriptional response of mother corms to temperature incubation. GO enrichment analysis of DEGs between 22°C and 4°C incubation revealed significant enrichment of processes related to cell wall and developmental regulation, circadian rhythm, response to oxidative and osmotic stress, xyloglucan metabolism, nucleosome assembly, hydrogen peroxide catabolic process, polysaccharide catabolic process and electron transport chain activity (Figure 5D). The enrichment of polysaccharide catabolic processes suggests that low-temperature treatment induces substantial metabolic reprogramming in the mother corm.

KEGG analysis identified plant hormone signal transduction as a major enriched pathway in temperature-treated mother corms (Figure 5E). Other enriched pathways included Mitogen-Activated Protein Kinase (MAPK) signalling, photosynthesis, photosynthesis–antenna proteins, circadian rhythm, flavonoid biosynthesis, degradation of flavonoids, starch and sucrose metabolism, biosynthesis of various plant secondary metabolites, and phenylpropanoid biosynthesis. These results indicate that low-temperature exposure affects multiple interconnected processes, including hormone signalling, carbohydrate metabolism, stress responses and secondary metabolism.

The expression patterns of selected genes provided additional evidence for temperature-dependent metabolic reprogramming in mother corms (Figure 5F). Genes involved in carbohydrate metabolism, including *alpha-amylase (AMY), beta-amylase (BAM)*, *sucrose synthase (SS), Sucrose-Phosphate Synthase (SPS)*, *Phosphoglucomutase (PGM)*, *Phosphoglucose Isomerase (PGI)*, *alpha-glucan, water dikinase (GWD)* and *Trehalose Phosphate Synthase (TPS)* like genes, showed marked changes following 4°C incubation. While *ADP-Glucose Phosphorylase (AGP), Cell Wall Invertase (CWIN)* and *Sucrose Synthase (SS)* were upregulated in RT incubated Mother corm. The increased representation of starch- and sucrose-metabolism genes is consistent with enhanced mobilization and utilization of stored carbohydrates in cold-treated mother corms. In addition, several *SWEET* transporter genes exhibited differential expression like *SWEET14a, and SWEET3a*, were upregulated in cold-treated mother corms, while *SWEET13a, Sucrose transporter (SUT) 2 and SWEET2a* were upregulated in RT incubated Mother corm indicating that low temperature may alter intracellular and intercellular sugar transport ((Supplementary Figure 10). Hormone-associated genes, particularly those related to gibberellin and auxin signalling, were also strongly affected, including *gibberellin 3-beta-dioxygenase (GA3OX),* gibberellin receptor *GIBBERELLIN-INSENSITIVE DWARF (GID) 1A, auxin response factors (ARFs), Auxin-responsive genes* and *Auxin Response Factors (ARGs)*.

### Sugar Transporters Display Source–Sink Tissue-Specific Expression

To investigate the functional diversity of SWEET sugar transporters in saffron, we analyzed their expression patterns in mother and daughter corms grown under long-day conditions following pre-incubation at room temperature (RT, 22 °C) or cold (4 °C) treatment. The analysis revealed distinct, coordinated patterns associated with tissue-specific carbon allocation and temperature responses. *CsatSWEET16* was specifically upregulated in developing daughter corms. In contrast, *CsatSWEET14* and *CsatSWEET17* were differentially expressed in both mother and daughter corms and exhibited reciprocal expression patterns in response to cold treatment (Supplementary Figure 11). In daughter corms, *CsatSWEET14* was highly expressed under RT but strongly downregulated by cold, whereas in mother corms, it was suppressed at RT and induced by cold. *CsatSWEET17* showed the opposite pattern, being upregulated in cold-treated daughter corms but downregulated in cold-treated mother corms. Collectively, the results suggest that *CsatSWEET16* may promote sugar import and storage in developing daughter corms, while cold-induced *CsatSWEET14* expression in mother corms may facilitate carbohydrate mobilization to support daughter-corm development. The coordinated regulation of CsatSWEET14, CsatSWEET16, and CsatSWEET17 therefore appears to contribute to temperature-dependent source–sink dynamics in saffron.

### Identification of a common *Heading Date 3A (FT-like)* gene from source tissues

To identify source-specific transcriptional signals associated with the regulation of saffron corm development, we integrated DEGs from three transcriptomic datasets representing distinct environmental and developmental contexts: leaf tissues under LP versus SP conditions, leaf tissues collected in November versus March and mother corms subjected to room-temperature incubation versus 4°C incubation. In addition, the November versus March leaf transcriptomic comparison from our previous transcriptome dataset (Jose-Santhi et al., 2024) (PRJNA976833 and Supplementary Table 7) was incorporated to provide an independent developmental reference for seasonal transcriptional changes. DEGs were identified using a threshold of |log₂FC| > 2 and adjusted *p*-value (*padj*) < 0.05. This comparative approach enabled the identification of shared and source-specific transcriptional responses potentially associated with environmental cues and developmental progression during saffron corm formation.

The comparative analysis revealed a relatively small set of genes that were consistently differentially expressed across the three datasets (Figure 6A). The overlap between the datasets indicated that a subset of genes responded consistently to changes in photoperiod, developmental stage and temperature, suggesting that these genes may represent components of a common regulatory mechanism controlling corm development. Among the common DEGs, several genes were associated with transcriptional regulation, like *AP2-like Ethylene-Responsive Transcription Factor, Target of Eat (*TOE) 3, NAC 29-like, *leucine-rich repeat extension (LRX)-like protein* 5, *HEADING DATE 3A (Hd3a) isoform X2*, Ethylene-Responsive *Transcription Factor* (*ERF) 034-like*, *ATP-binding cassette sub-family C member (ABCC) 8*, proline-rich protein *DC2.15-like*, and *Hydroperoxide dehydratase* protein (Figure 6B). Notably, the common HEADING DATE 3A isoform X2 (FT-like) gene was consistently identified as a differentially expressed gene across all three transcriptomic comparisons and was subsequently renamed *CsatFT2*.

**Figure 6.**
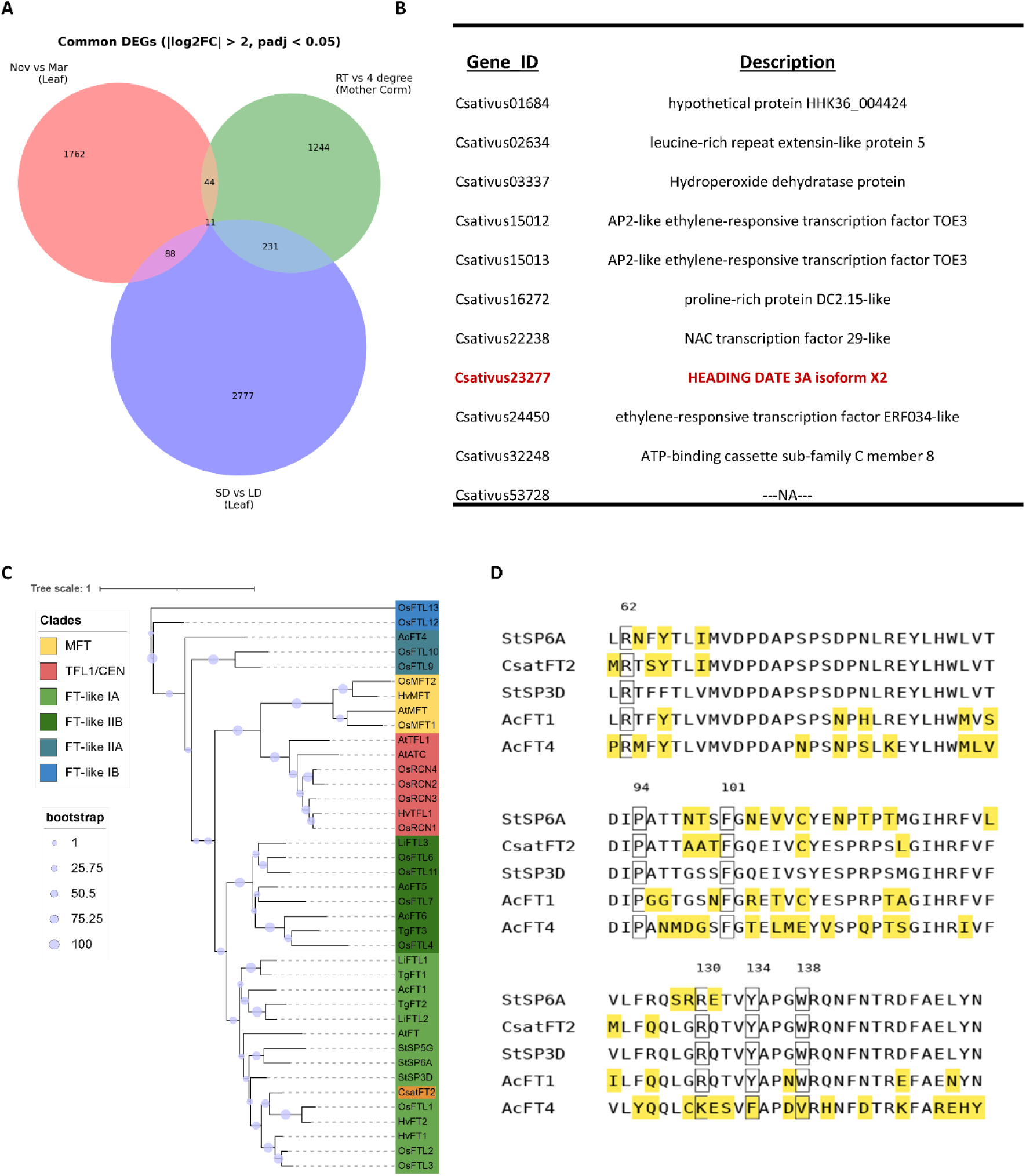
Identification and characterization of common *Heading Date 3A (FT-like)* gene differentially expressed genes in source tissues. **(A)** Venn diagram showing the overlap of common differentially expressed genes (DEGs; |log₂FC| > 2, padj < 0.05) identified from the leaf transcriptome under SP versus LP conditions, November vs March and mother corm transcriptome under 4°C versus room-temperature incubation. **(B)** List of common DEGs identified between the three comparisons, and the saffron *HEADING DATE 3A isoform X2 (CsatFT2)* gene highlighted in red. **(C)** Phylogenetic analysis of the saffron FT-like protein showing its relationship with FT/TFL1 family members and placement of *CsatFT2* within the canonical FT clade. Bootstrap values are indicated at the nodes. **(D)** Multiple sequence alignment of conserved regions of saffron CsatFT2 Protein with Tuber and Bulb inducing FT-like proteins. Conserved amino acid residues are highlighted in box, showing conservation of characteristic residues associated with FT protein function. R62/P94/F101/R130 Key residues for FT binding to 14-3-3 proteins; Y134/W138: key residues that distinguish floral inducers from repressors in FT homologs.

The comparative analysis revealed a relatively small set of genes that were consistently differentially expressed across the three datasets (Figure 6A). The overlap between the datasets indicated that a subset of genes responded consistently to changes in photoperiod, developmental stage and temperature, suggesting that these genes may represent components of a common regulatory mechanism controlling corm development.

Among the common DEGs, several genes were associated with transcriptional regulation, like *AP2-like Ethylene-Responsive*, *HEADING DATE 3A (Hd3a) isoform X2*, Ethylene-Responsive *Transcription Factor* (*ERF) 034-like*, *ATP-binding cassette sub-family C member (ABCC) 8*, proline-rich protein *DC2.15-like*, and *Hydroperoxide dehydratase* protein (Figure 6B). Notably, the common HEADING DATE 3A isoform X2 (FT-like) gene was consistently identified as a differentially expressed gene across all three transcriptomic comparisons and was subsequently renamed *CsatFT2*.

Because FT proteins are established integrators of environmental signals and developmental transitions and underground storage organ formation, the identification of *CsatFT2* in all three transcriptomic comparisons suggested that this FT-like gene may function as a molecular link between environmental cues and corm developmental responses. The consistent differential expression of *CsatFT2* under altered photoperiod, developmental progression and temperature treatment further supported its potential involvement in the regulation of daughter corm development. To determine the evolutionary relationship of CsatFT2 with established FT/TFL1 family members, a phylogenetic analysis was performed (Figure 6C and Supplementary Table 8). CsatFT2 clustered within the canonical FT clade, rather than with FT-like floral repressors such as TERMINAL FLOWER 1 (TFL1)-type proteins. Its placement within the FT group supports the classification of CsatFT2 as a putative flowering-inducing FT homolog and suggests that it may retain functional characteristics of canonical FT proteins.

Multiple sequence alignment with tuber- and bulb-inducing FT-like proteins further revealed conservation of key residues in CsatFT2 (Figure 6D). In particular, R62, P94, F101 and R130, which have been implicated in FT interaction with 14-3-3 proteins and formation of the florigen activation complex, were conserved in CsatFT2. In addition, Y134 and W138, residues associated with the functional distinction between floral-inducing FT proteins and FT/TFL1-like repressors, were conserved. The presence of these characteristic residues provides additional molecular evidence supporting the functional classification of CsatFT2 as an FT-like protein. Together, the transcriptomic, phylogenetic and sequence-comparison analyses identify *CsatFT2* as a possible candidate regulator of saffron developmental responses to photoperiod and temperature.

### Heterologous expression in Arabidopsis and VIGS-mediated downregulation in saffron suggest that *CsatFT2* primarily contributes to corm development rather than flowering

To functionally characterize the role of *CsatFT2*, we first examined its ability to complement the flowering phenotype of the *Arabidopsis thaliana ft-1* mutant in Ler background. Constitutive expression of *CsatFT2* in the *ft-1* background resulted in an earlier-flowering phenotype compared with the *ft-1* mutant; however, flowering remained significantly delayed relative to the wild type (Figure 7A), suggesting only a partial rescue of the flowering phenotype. *CsatFT2*-overexpressing ft-1 plants produced significantly more rosette leaves at the time of flowering than both the Ler and *ft-1* plants (Figure 7C). The *CsatFT2*-overexpressing lines also flowered significantly earlier than the *ft*-1 mutant, although flowering occurred much later than in the Ler wild type (Figure 7D and Supplementary figure 12). These observations demonstrate that *CsatFT2* can partially complement the late-flowering phenotype of the *ft-1* mutant, supporting its functional association with the FT-mediated flowering pathway.

**Figure 7.**
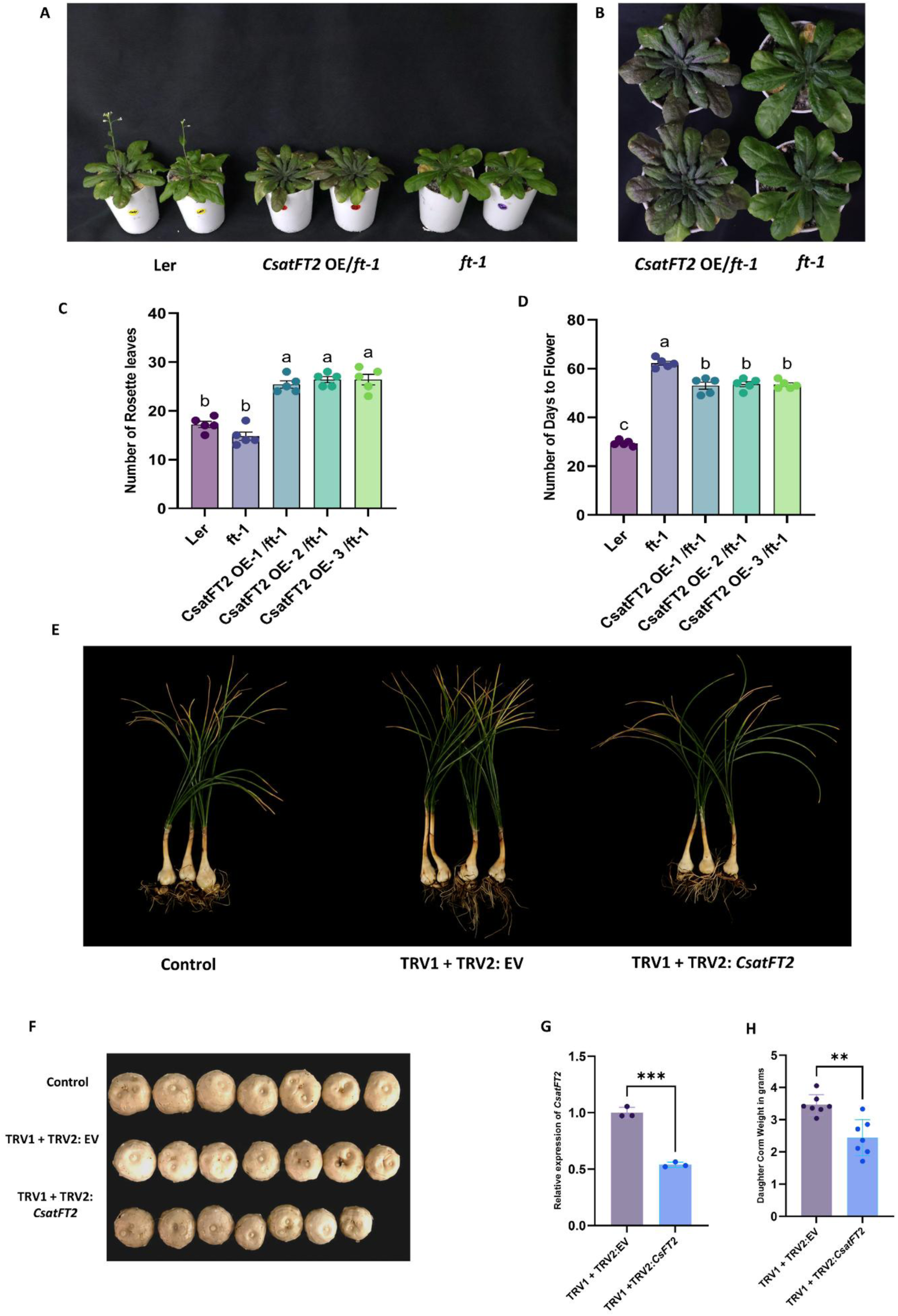
Functional characterization of CsatFT2 and its role in saffron flowering and daughter corm development. **(A)** Heterologous expression of CsatFT2 in the *Arabidopsis thaliana* **ft-1** mutant. Representative plants showing complementation of the late-flowering phenotype following constitutive expression of CsatFT2. **(B)** Representative rosettes leave phenotypes of *Arabidopsis* plants expressing CsatFT2 compared with the corresponding control and *ft-1* mutant plants. **(C)** Number of rosettes leaves at the time of flowering in control, *ft-1*, and CsatFT2-expressing plants. **(D)** Number of days required for flowering, demonstrating the effect of CsatFT2 expression on flowering time in the *ft-1* genetic background. **(E)** Representative phenotype of saffron corms following virus-induced gene silencing (VIGS) of CsatFT2 compared with the appropriate VIGS control. **(F)** Representative daughter corm phenotypes following harvest from CsatFT2-silenced and control plants, showing the effect of CsatFT2 suppression on daughter corm development. **(G)** Relative expression levels of *CsatFT2* in leaves following VIGS treatment, confirming the reduction of CsatFT2 transcript abundance in silenced plants. **(H)** Daughter corm size following *CsatFT2* VIGS treatment. Corm size was assessed based on the measured corm weight, demonstrating the effect of *CsatFT2* silencing on daughter corm growth. Data are presented as mean ± SE, with Asterisks indicate statistically significant differences (*p* < 0.05, Student’s *t*-test). Different lowercase letters indicate statistically significant differences among treatments based on one-way ANOVA followed by Tukey’s post-hoc test.

We next investigated whether *CsatFT2* contributes to daughter corm development in saffron using virus-induced gene silencing (VIGS). Corms in which *CsatFT2* was silenced displayed an altered developmental phenotype compared with the control plants (Figure 7E & F). Following harvest, *CsatFT2*-silenced plants produced visibly smaller daughter corms than the control and empty-vector VIGS plants (Figure 7F). The effectiveness of gene silencing was confirmed by quantitative expression analysis, which showed a significant reduction in *CsatFT2* transcript abundance in leaves of *CsatFT2*-VIGS plants compared with the TRV1 + TRV2 empty-vector control (Figure 7G). Consistent with the observed phenotype, suppression of *CsatFT2* resulted in a significant reduction in daughter corm weight (Figure 7H). The average daughter corm weight decreased from approximately 3.4g in the control plants to approximately 2.4g following *CsatFT2* silencing. Thus, reduction of *CsatFT2* expression was associated with impaired daughter corm development. Taken together, the heterologous complementation and saffron VIGS experiments provide functional evidence that CsatFT2 is a functional FT-Like gene and likely play a role in daughter corm development.

## Discussion

Saffron corm development is a complex developmental process regulated by the interaction of environmental cues and the physiological status of the plant. Obtaining corms of flowering competent size is essential for propagation and obtaining optimum yield. The comprehensive study studying corm development in saffron has been limited. The present study demonstrates that both photoperiod and temperature influence the timing and extent of daughter corm development, but they appear to do so through partially distinct and conserved mechanisms involving source–sink relationships, carbohydrate mobilization, hormonal regulation, and FT-mediated developmental signalling. This study establishes links between environmental cues and conserved and novel molecular regulators, identifying potential targets for agro-biotechnological strategies to enhance corm quality.

### Photoperiod acts as a cue for daughter corm formation

Under natural conditions, daughter-corm formation in saffron occurs during the period of increasing day length (Jose-Santhi et al., 2024; Pallotti, Renau-Morata, Cardone, Nebauer, Albiñana Palacios, Rivas-Sendra, Segui-Simarro, & Molina, 2024; Begoña Renau-Morata et al., 2012). This seasonal sequence suggests that saffron may use photoperiod as an environmental cue to promote corm development sufficiently early to allow adequate reserve accumulation before the onset of summer dormancy. Long photoperiods promoted earlier and enhanced corm development, indicating that sustained photoperiod exposure provides a key environmental cue for the transition from vegetative growth to storage-organ development, a response not evident under short photoperiods. In contrast, short photoperiods sustained vegetative growth, as evidenced by continued leaf growth. This growth pattern is consistent with field conditions, where vegetative growth peaks and ceases in late January to early February, followed by corm development (Begoña Renau-Morata et al., 2012). Photoperiodic regulation of storage-organ formation is well established across diverse plant species, although the direction of the response varies according to species. Potato (*Solanum tuberosum*), is a classic example of a short-day response, where shortening day length promotes tuber initiation, however modern cultivars have been selected for reduced photoperiod sensitivity, allowing cultivation across a wider range of latitudes (Ma et al., 2025). In contrast, onion (*Allium cepa*) exhibits a long-photoperiod-dependent bulb formation response, and commercial cultivars are classified according to their photoperiodic requirements into short-, intermediate-, and long-photoperiod types (Lee et al., 2013b). This variation illustrates how photoperiodic control of storage-organ formation can evolve according to the seasonal environments in which a species has adapted.

Interestingly, plants grown under long photoperiods accumulated higher levels of sugars, particularly sucrose, in leaves than those under short photoperiods, despite comparable photosynthetic efficiency. This suggests that corm initiation is influenced more by photoassimilate availability, particularly sugars in source tissues, than by photosynthetic capacity. Consistent with this, field-grown plants maintain relatively stable photosynthetic rates throughout the vegetative period (November–May), whereas corm initiation coincides with increasing photoperiod in late January to early February (Begoña Renau-Morata et al., 2012). Similarly, in *Crocus vernus*, carbon fixation remained relatively constant across the growth period under contrasting temperatures, whereas total sugar accumulation was associated with corm size (Lundmark, Hurry, & Lapointe, 2009). Together, these observations support a model in which increasing photoperiod promotes sugar accumulation in leaves, providing an environmentally regulated metabolic cue for corm initiation and coordinating the transition from vegetative growth to storage-organ development. This response parallels long-photoperiod-induced bulb initiation in onion, while highlighting species-specific photoperiodic regulation of storage-organ development.

### Elevated Temperature imposes a trade-off between developmental acceleration and biomass accumulation

Elevated temperature accelerated the cessation of leaf growth and the onset of senescence, resulting in earlier corm maturation but reduced corm growth and final corm weight. Earlier senescence likely shortens the period of photoassimilate supply to developing corms, explaining their earlier maturation but lower final biomass under elevated temperature. Similarly, in *Crocus vernus*, elevated temperature resulted in lower daughter-corm biomass, likely due to accelerated leaf senescence, consistent with our observations (Badri, Minchin, & Lapointe, 2007; Lundmark et al., 2009). A similar negative effect of elevated temperature on storage-organ productivity has been reported in potato, where high temperature suppresses tuber initiation and development and reduces tuber yield. In warm conditions can promote excessive shoot growth and alter assimilate partitioning away from tubers, while also reducing the duration of tuber bulking. Temperature stress can further impair photosynthetic performance and carbohydrate metabolism, thereby limiting the supply of assimilates available for storage (Hancock et al., 2014; Van Dam, Kooman, & Struik, 1996). Thus, the reduction in saffron corm weight under elevated temperature may similarly reflect a combination of shortened corm-bulking duration and reduced carbon availability for storage. Thus, temperature may regulate corm development not only by advancing maturation but also by shortening the developmental window for biomass accumulation revealing a trade-off between developmental rate and storage-organ growth.

### Mother corm can act as a, cold-mobilized carbon source for daughter-corm initiation

Pre-treatment of mother corms provided evidence that the mother corm functions not only as a storage organ but also as an immediate source of carbon supporting daughter-corm initiation. Exposure of mother corms to 4°C substantially accelerated daughter-corm development. Notably, cold-treated mother corms were able to initiate daughter corms even under soilless conditions, demonstrating that newly assimilated carbon from the developing shoot is not essential for the earliest stages of daughter-corm initiation. Instead, the mother corm appears to provide sufficient pre-existing reserves to support the initial establishment and growth of the daughter corm.

The contribution of pre-existing USOs to the initiation of new storage organs remains relatively underexplored in geophytes. Nevertheless, studies in tulip and saffron suggest that mother storage organs can provide both metabolic resources and developmental signals during daughter-organ formation. In tulip, exposure of the mother bulb to low temperature following floral induction was sufficient to promote daughter-bulb production, indicating that temperature perception by the mother storage organ can influence subsequent vegetative development (Saniewski & Okubo, 2004). In saffron, previous studies have similarly shown that the mother corm contributes carbohydrates and nutrients during the early stages of daughter-corm swelling and cell expansion, after which photosynthetic assimilation by emerging leaves increasingly contributes to daughter-corm growth (B Renau-Morata et al., 2013; Begoña Renau-Morata et al., 2012).

The reduction in mother-corm biomass following cold treatment as well as increased sucrose, together with CFDA tracing, further supports enhanced source-to-sink mobilization following cold exposure. The high levels of soluble sugars have been implicated as signal for storage organ initiation in saffron (Pallotti, Renau-Morata, Cardone, Nebauer, Albiñana Palacios, Rivas-Sendra, Segui-Simarro, & Molina, 2024). Increased CFDA fluorescence at the sites of daughter-corm initiation indicates the movement of stored assimilates from the mother corm toward developing daughter corms. These observations suggest that low temperature may influence corm development through two complementary processes: it may act as an environmental signal promoting developmental progression while simultaneously enhancing the mobilization and redistribution of stored carbohydrates. The mother corm can therefore be viewed as a transient source organ that supplies carbon to the developing daughter corm before the newly emerging leaves become sufficiently photosynthetically active.

### Enhanced Sink Strength, Sugar Import, and Starch Synthesis Promote Daughter-Corm Development Under Corm Growth-Promoting Conditions

Regardless of the source or growth-promoting condition (LP or LT), developing daughter corms consistently exhibited enhanced sink strength. To sustain this strong sink activity, genes involved in sugar transport, sucrose catabolism, and starch biosynthesis were strongly upregulated in newly developing daughter corms. In particular, *Sucrose Synthase* and *Invertase*, which catalyze sucrose cleavage to generate carbon substrates for subsequent starch biosynthesis, showed increased expression, supporting active carbon import and storage during corm development. Notably, *Sucrose Synthase* and *Invertase* have also been implicated in storage-organ formation in several geophytes, including saffron and potato, further supporting their role in corm development (Morrell & Rees, 1986; Pallotti, Renau-Morata, Cardone, Nebauer, Albiñana Palacios, Rivas-Sendra, Segui-Simarro, & Molina, 2024). Enhanced *SUSy* activity has also been associated with increased tuber yield in potato through greater starch accumulation (Baroja-Fernández et al., 2009). In saffron, Pallotti et al. (2024) suggested, based on enzyme activity, that SUSy may primarily contribute to sucrose cleavage to support corm growth and storage.

In addition to sucrose catabolic enzymes, genes involved in starch biosynthesis namely *AGPPase*, *Starch Synthase, SBE, GBSS* etc were highly upregulated in daughter corms that are required for frequent conversion of hexose into starch for storage. Starch biosynthesis genes are consistently upregulated during the development of underground storage organs (USOs), in several other plants like cassava and potato(Sojikul et al., 2015; X. Xu, van Lammeren, Vermeer, & Vreugdenhil, 1998). *AGPPase* has been identified to have role in corm formation in both saffron and gladiolus (Jose-Santhi et al., 2024; Pallotti, Renau-Morata, Cardone, Nebauer, Albiñana Palacios, Rivas-Sendra, Segui-Simarro, & Molina, 2024; Seng et al., 2016; Tiessen et al., 2002) and other geophytes (Ma et al., 2025; Miao et al., 2016; Tiessen et al., 2002). Similarly, other starch-biosynthetic enzymes, including Starch Synthases such as *Starch Synthase 5*, have been implicated in starch accumulation during potato tuber development (S. Hu et al., 2025). Overall, these genes represent promising candidates for enhancing sink strength and improving corm development through targeted modulation of their activity.

In developing corms, sucrose transporters including *ERD6, SUT4*, and *SWEET16* were strongly upregulated, indicating active sugar import. *SUT4* and *SWEET16* showed pronounced corm-specific expression, consistent with their sink-associated roles and similar to the sink-specific role of *StSUT4* in potato (Chincinska et al., 2008). Notably, *CsatSWEET16* was exclusively expressed in daughter corms irrespective of temperature, identifying it as a potential sink-specific transporter. In contrast, the reciprocal temperature-dependent expression of *CsatSWEET14* and *CsatSWEET17* further highlights the metabolic and source–sink divergence between mother and daughter corms.

### Transcriptional Reprogramming of Source Tissues During Photoperiod- and Temperature-Mediated Corm Development

In leaf tissue, extended photoperiods reconfigure circadian, hormonal, and carbohydrate transport systems to promote the export of photoassimilates toward underground sinks. Regulators of the photoperiodic floral timing network, such as *HEADING DATE 3A*, *CONSTANS-like 3*, *CYCLIC DOF FACTOR 2*, *APRR9*, *REVEILLE-like 2*, and *LHY-like* undergo marked differential expression, providing direct evidence that saffron may co-opts canonical flowering cascades to regulate underground storage organ development. LHY influences starch and sucrose synthesis through regulation of GBSS and OsmK (Tenorio, Orea, Romero, & Mérida, 2003), enhancing sucrose export to sink tissues. This is accompanied by an elevation of auxin signaling components, including *SAUR50-like*, *SAUR68-like*, and *ARF11*, alongside gibberellin modulators such as *GA20-oxidase 2* and the DELLA repressor *SLR1*, whereas catabolic *GA2-oxidase* is elevated under. Concurrently, long photoperiods activate *Sucrose-Phosphate Synthases*, *SWEET* efflux carriers, *ERD6-like* hexose transporters, and *AKT2* phloem potassium channels to facilitate active phloem loading and systemic assimilate partitioning toward the corm sink, in contrast to short-photoperiod leaves which prioritize localized sucrose turnover through invertases and sucrose synthases (Wang, Yeh, & Tsai, 2001).

Complementing foliar photoperiodic signaling, cold pre-incubation of the mother corm triggers rapid reserve mobilization directly from stored tissue. Low temperatures stimulate the expression of major starch-degrading and interconverting enzymes, including *AMY, BAM, α-Glucan water dikinase*, *Phosphoglucomutase*, and *Phosphoglucose* isomerase, converting starch into mobile sucrose and hexoses. Transporter-mediated export is simultaneously enhanced through the induction of *SWEET14a* and *SWEET3a*, while altered expression of *GA3-βdioxygenase*, the *GID1A* receptor, and multiple auxin response factors were differentially expressed the mother corm during active reserve depletion upon planting. Together, foliar long-photoperiod perception and mother-corm cold mobilization function as complementary environmental drivers, synergistically channelling assimilates toward the daughter corm to drive early initiation, rapid bulking, and developmental maturation.

### CsatFT2 as a convergent molecular link between environmental cues and corm development

A major outcome of the transcriptomic analysis was the identification of a common FT-like gene across independent developmental and environmental comparisons. Comparison of DEGs from photoperiod-treated leaves, November versus March leaves, and cold- versus room-temperature-treated mother corms consistently identified a *HEADING DATE 3A*-like gene, subsequently designated *CsatFT2*. Its recurrence across these independent datasets suggests that *CsatFT2* may represent a point of convergence between photoperiodic, developmental, and temperature-responsive pathways regulating corm development.

The identification of an FT-like gene was particularly notable given the established roles of FT family members in storage-organ development. Although FT is classically recognized as a floral inducer, FT-like proteins have been repeatedly co-opted to regulate underground storage organs (Khosa et al., 2021). In potato, *StSP6A* promotes tuberization, whereas *StSP5G* acts antagonistically to suppress tuber formation under long days (José A Abelenda, Cruz-Oró, Franco-Zorrilla, & Prat, 2016) (Navarro et al., 2011). Similarly, *AcFT1* promotes long-day-induced bulb formation in onion, while *AcFT4* negatively regulates bulbing (Lee, Baldwin, Kenel, McCallum, & Macknight, 2013a). FT homologs implicated in yam (Ried et al., 2025) and cassava (Xia et al., 2025) storage-organ development further support the diversification of FT function beyond flowering. Thus, *CsatFT2* represented a strong candidate for investigating the molecular regulation of daughter-corm development in saffron.

CsatFT2 was classified as a functional FT protein based on its conserved amino acid residues and greater similarity to FTs implicated in USO formation. Functional analyses provided further support for this prediction. Heterologous expression of CsatFT2 in the Arabidopsis ft-1 mutant partially rescued the late-flowering phenotype, suggesting that flowering may not be its primary function. In contrast, another saffron FT homolog, *CsatFT3*, exhibits flowering-specific expression, and functional analysis confirmed its role in flowering regulation in saffron (Kalia, Jose-Santhi, Sheikh, & Singh, 2026). More importantly, transient VIGS-mediated suppression of *CsatFT2* reduced its transcript abundance and was associated with delayed daughter-corm development and reduced corm biomass, supporting a positive role for CsatFT2 in daughter-corm development. However, the molecular mode of action of CsatFT2 in regulating corm development remains to be elucidated. Nevertheless, the functional characterization of CsatFT2 provides preliminary and supporting evidence for its role in saffron corm development, suggesting a conserved yet divergent function of FT-like proteins in regulating both sexual and asexual modes of propagation in saffron, as reported in other geophytes (Khosa et al., 2021).

Transcriptomic analyses further identified several source–sink-specific molecular regulators that may act in coordination with CsatFT2 to regulate corm development. Recent studies have shown that the potato FT homolog SP6A interacts with the sugar transporter SWEET11b, potentially limiting sucrose leakage into the apoplast and promoting symplasmic unloading (José A. Abelenda et al., 2019). Similarly, in onion *SUCROSE:SUCROSE1-FRUCTOSYLTRANSFERASE* (1-*SST*) gene, expression was higher in bulb-forming AcFT1-overexpressing plants than in non-bulbing AcFT4-overexpressing plants, suggesting that these FT homologs may regulate carbohydrate metabolism during bulb formation (Lee et al., 2013b). These findings suggest that FT-like proteins may participate in source–sink communication by regulating carbohydrate partitioning and influencing sink demand. Consistent with this possibility, several sugar transporter genes identified in the present study co-expressed with *CsatFT2* and exhibited source- or sink-specific expression, suggesting that they may represent potential downstream components of the CsatFT2 regulatory pathway. Notably, *CsatSWEET14* showed source-specific upregulation under corm-promoting conditions, whereas *CsatSWEET17* exhibited an opposite expression pattern in sink tissues, further supporting their potential involvement in CsatFT2-mediated regulation of source–sink relations during corm development.

### High sugar accumulation in source tissues can be metabolic cue for corm development

In the present study, we found that, irrespective of the source tissue whether the mother corm initially or the leaves at later stages, sugar accumulation, particularly sucrose, was associated with daughter corm development. Sugars, mainly sucrose, can both act as energy as well as signalling molecule. The source-sink homeostasis is determined by environment and endogenous factors. In saffron, increasing day length promoted more sugar accumulation in leaves and thus can act as a developmental switch toward storage organ formation, thereby ensuring sufficient time for corm maturation and reserve accumulation before summer dormancy. Similarly, during the early stages of vegetative growth, low temperatures altered stored-starch metabolism, resulting in increased sucrose accumulation in the mother corms, which was subsequently remobilized to support daughter corm development. These findings further support previous studies suggesting a regulatory role for sugars in corm development in saffron and other geophytes (Pallotti, Renau-Morata, Cardone, Nebauer, Albiñana Palacios, Rivas-Sendra, Segui-Simarro, & Molina, 2024) (Lundmark et al., 2009) (Badri et al., 2007). This is further supported by (El Merzougui et al., 2026) Merzougui et al. (2026), who reported enhanced corm development at higher sucrose concentrations in vitro.

## Conclusion

In conclusion our study demonstrates that saffron daughter corm development is regulated by the coordinated action of photoperiod, temperature and carbohydrate availability. Long photoperiod accelerates daughter corm initiation and promotes greater corm growth, while short photoperiod prolongs vegetative growth and results in smaller corms. Elevated temperature accelerates senescence and developmental progression but negatively affects final corm biomass. In contrast, pre-exposure of mother corms to low temperatures strongly accelerates daughter corm initiation, apparently through enhanced mobilization and translocation of stored carbohydrates from the mother corm (Supplementary Figure 13). These findings align with saffron’s natural adaptation to regions characterized by prolonged winters, where extended photoperiods and low temperatures co-occur.

Transcriptomic analyses revealed coordinated changes in carbohydrate metabolism, sugar transport, phytohormone signalling, circadian regulation, stress responses and developmental pathways. *CsatFT2* emerged as a conserved FT-like candidate across photoperiodic, developmental and temperature comparisons. CsatFT2 is a conserved, functional FT-like protein that partially complements the *Arabidopsis ft-1* defect. Its downregulation in saffron delayed daughter-corm development and reduced corm size, supporting its role in corm development.

Taken together, the study proposes that saffron corm development is governed by an integrated environment–carbon–developmental signalling network, in which long photoperiod provides a developmental cue, low temperature promotes mobilization of mother-corm reserves, and photosynthetically or stored carbohydrates derived sucrose support daughter corm growth **(Figure 8)**. Within this network, *CsatFT2* represents a potential molecular link between environmental signals and developmental transition, providing a mechanistic framework for understanding how seasonal cues regulate corm formation and ultimately influence saffron productivity and flowering competence. Beyond its mechanistic interest, this work has practical relevance for saffron cultivation, where corm size is a key determinant of subsequent flowering and yield, The finding that a brief, defined cold pre-treatment of mother corms is sufficient to advance and enhance daughter-corm formation suggests a practical, low-cost pre-planting treatment for improving propagation efficiency in nurseries and commercial plantations, analogous to cold-based dormancy-breaking treatments used in other geophyte and bulb crops.

**Figure 8.**
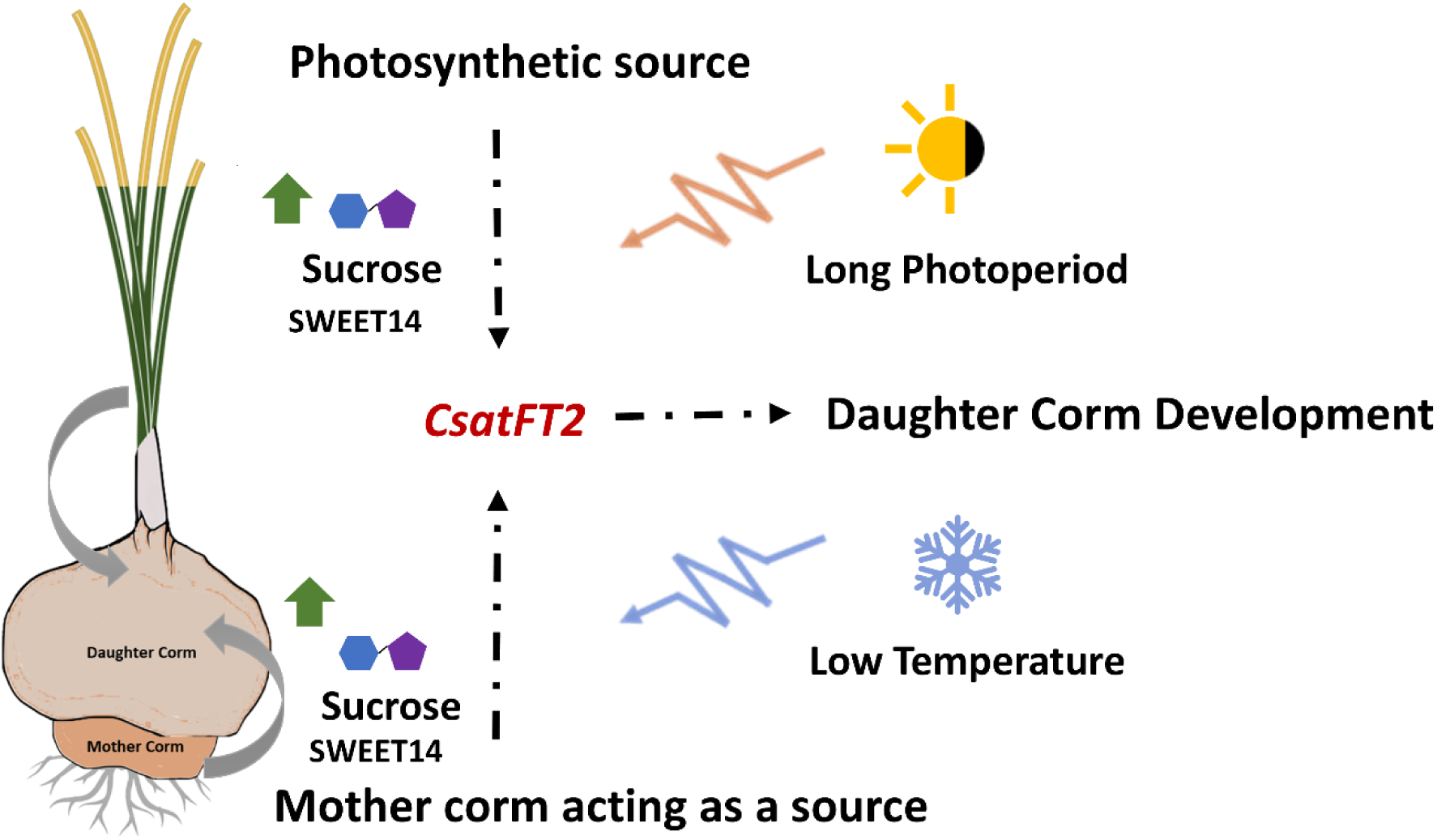
Proposed model illustrating the environmental and molecular regulation of daughter corm development in saffron. Photosynthetic leaves provide assimilated carbon to the developing daughter corm, while the mother corm acts as an important source of stored carbohydrates during daughter corm development. A long photoperiod promotes daughter-corm development, accompanied by increased sucrose accumulation in leaves and enhanced expression of *CsatFT2*, suggesting a role for sucrose and CsatFT2 in integrating photoperiodic signals with corm development. Low-temperature exposure of the mother corm also promotes daughter-corm development, potentially by enhancing sucrose accumulation, mobilizing stored carbohydrates, and activating developmental signalling pathways. The proposed model suggests that photoperiod and temperature act as environmental cues, while photosynthetic carbon supply and mobilization of mother-corm reserves contribute to increased sucrose availability, providing metabolic resources for daughter-corm growth. CsatFT2 may function as a molecular component linking environmental signals with daughter-corm development. Dashed arrows indicate proposed regulatory or functional relationships.

## Acknowledgments

We acknowledge the financial support by the Council of Scientific and Industrial Research (MLP201), and Department of Biotechnology (GAP0367) to Rajesh Kumar Singh. Senior Research Fellowship provided to Joel Jose-Santhi (CSIR), Diksha Kalia (UGC), Firdous Rasool Sheikh (CSIR), Sonali Kumari Manhas (UGC) and Nirupma Kumari (UGC) and Junior Research Fellowship to Sukriti (UGC) is gratefully acknowledged. The manuscript represents the CSIR-IHBT communication number “ ”.

## Contributions

RKS and JJS conceived and designed the study. JJS, DK, FRS, NK, SM, and Sukriti performed the experiments and data analysis. JJS and RKS wrote the manuscript. All authors read the article and approved the final manuscript.

## Data availability statement

The datasets generated during and/or analyzed during the current study are available from the corresponding author on request. The raw reads of RNA-Sequencing dataset used in the study has been deposited at the National Center for Biotechnology under project number “PRJNA1530699”.

## Generative AI statement

During the preparation of this manuscript, the authors used ChatGPT (OpenAI) for language editing, including improving grammar, phrasing, and clarity. The authors reviewed and edited all AI-assisted content and take full responsibility for the content of the manuscript.

## Supplementary information

**Supplementary Figure 1.** Phenology of saffron under filed conditions

**Supplementary Figure 2.** Phenotypes of daughter corms and leaves of long-photoperiod (LP) and short-photoperiod (SP) grown plants.

**Supplementary Figure 3.** Phenotypes of daughter corms and leaves of plants subjected to long photoperiod with high temperature (LPHT) and short photoperiod with high temperature (SPHT) treatments at 135 DAP.

**Supplementary Figure 4.** Representative longitudinal section of a pre-incubated mother corm showing the CFDA loading region and the region selected for fluorescence observation.

**Supplementary Figure 5.** Physiological and biochemical responses of saffron plants under long photoperiod (LP) and short photoperiod (SP) conditions.

**Supplementary Figure 6.** Volcano plot representing Differentially expressed genes in LP Vs SP leaves and LP Vs SP Daughter Corm

**Supplementary Figure 7.** Volcano plot representing Differentially expressed genes in RT Vs 4⁰C Daughter corm and RT Vs 4⁰C Mother Corm.

**Supplementary Figure 8.** CNET plot illustrating significantly upregulated genes and downregulated associated with daughter corm development in saffron.

**Supplementary Figure 9.** Heatmap representing differentially expressed SWEET transporter genes in daughter corm of LP vs SP and daughter corm during growth after RT and 4⁰C incubation.

**Supplementary Figure 10.** Heatmap representing differentially expressed SWEET transporter genes in leaves of LP vs SP and Mother corm during growth after RT and 4⁰C incubation.

**Supplementary Figure 11.** Heatmap representing differentially expressed SWEET transporter genes in mother corm and daughter corm during growth after RT and 4⁰C incubation.

**Supplementary Figure 12.** Representative phenotypes of Ler, CsatFT2-OE/ft-1, and ft-1 plants.

**Supplementary Figure 13.** Hypothetical model illustrating the phenology of saffron and the relative contribution of two major carbon sources, photosynthetic leaves and the mother corm, throughout the seasonal growth cycle.

**Supplementary Table 1.** List of Primer used in the study

**Supplementary Table 2.** DEGs LP vs SP in Leaves

**Supplementary Table 3.** DEGs LP vs SP in Daughter Corm

**Supplementary Table 4.** DEGs RTvs4⁰C in Daughter Corm

**Supplementary Table 5.** DEGs RTvs4⁰C in Mother Corm

**Supplementary Table 6.** Common DEGs in Daughter Corm all conditions

**Supplementary Table 7.** DEGs In NOV vs MAR in leaves

**Supplementary Table 8.** Accession IDs for Phylogenic tree

