## Supplementry Figures for "Low Temperature and Long Photoperiod Coordinate Corm Development in Saffron through a Conserved FLOWERING LOCUS T Homolog"

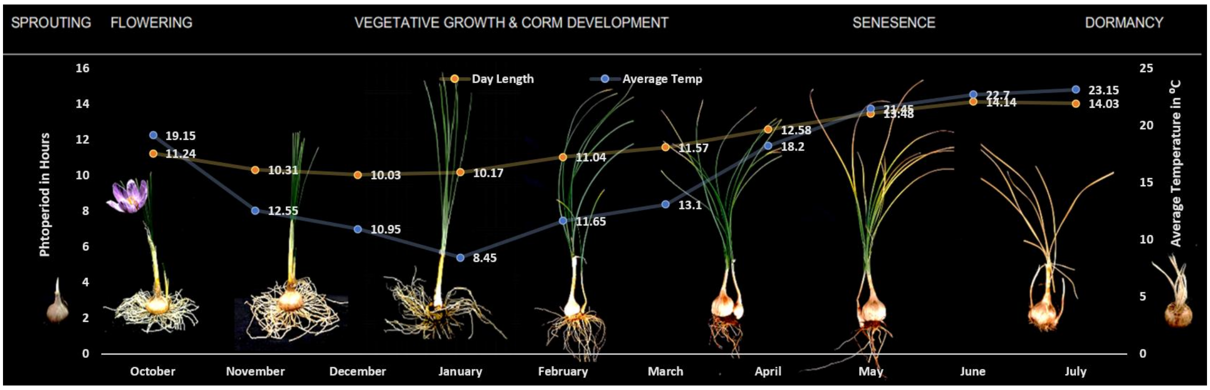


**Supplementary Figure 1. Phenology of saffron**. Phenology of saffron with average photoperiod and average temperature in Palampur condition. Under the agroclimatic conditions of Palampur, saffron (*Crocus sativus* L.) exhibits a distinct seasonal phenological cycle. Flowering generally occurs during October–November under declining temperature followed by active vegetative growth and daughter-corm development during November–April. From January to April, increasing temperature and photoperiod coincide with daughter-corm initiation, bulking, and maturation. Leaf senescence occurs during April–May as temperature rises followed by summer dormancy from May to August.

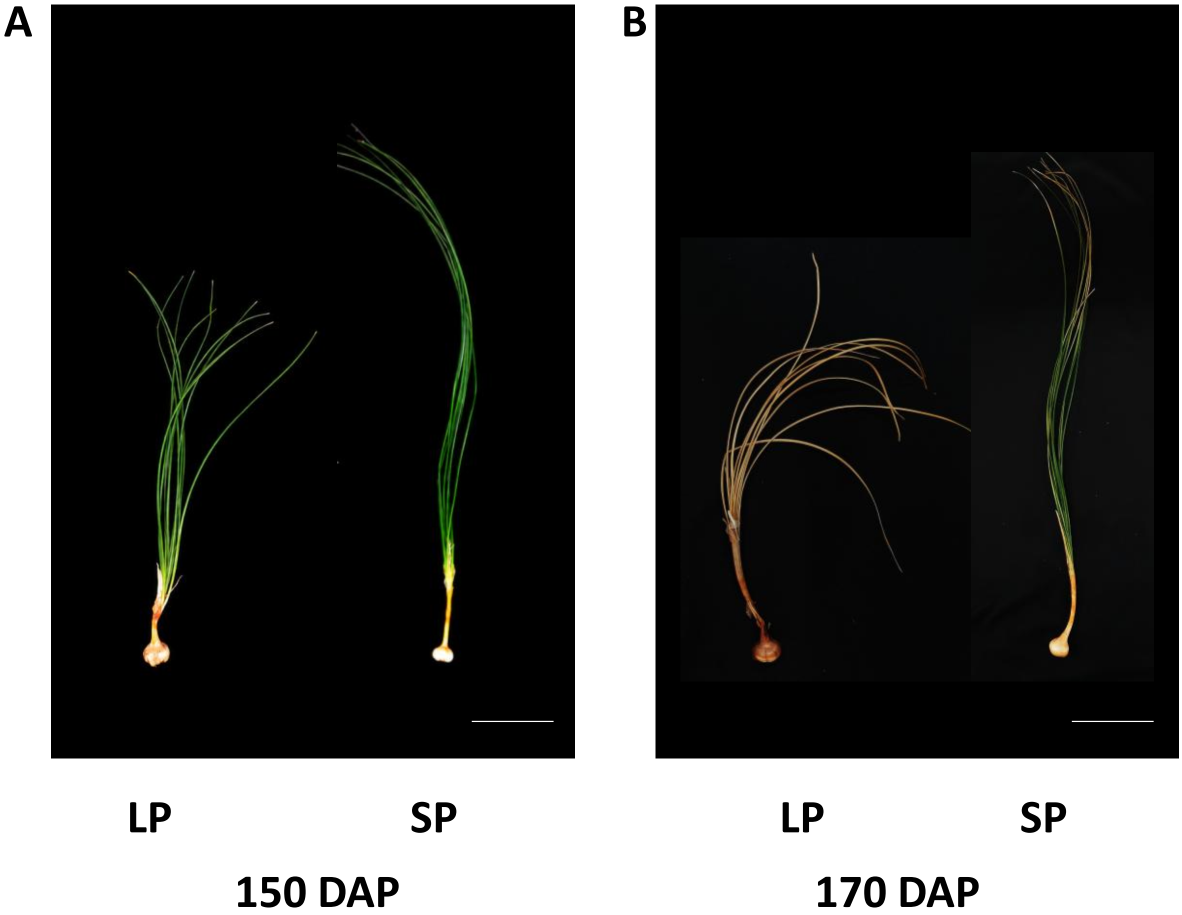



**Supplementary Figure 2. Phenotypes of daughter corms and leaves of long-photoperiod (LP) and short-photoperiod (SP) grown plants.** (A) Phenotypes at 150 DAP, showing greater leaf length in SP-grown plants. (B) Phenotypes at 170 DAP, showing prolonged vegetative growth in SP-grown plants. Scale bar = 10cm

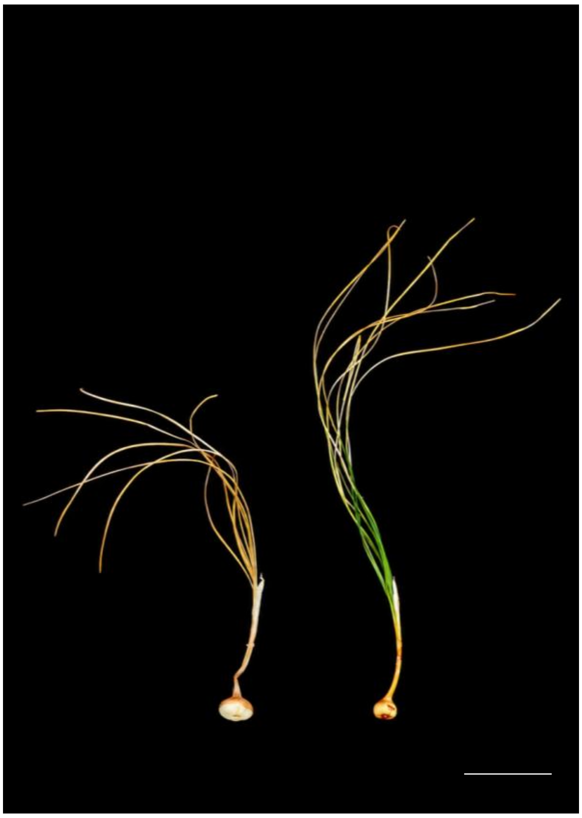

**LPHT** **SPHT**

**135 DAP**

**Supplementary Figure 3.** Phenotypes of daughter corms and leaves of plants subjected to long photoperiod with high temperature (LPHT) and short photoperiod with high temperature (SPHT) treatments at 135 DAP. Scale bar = 10cm

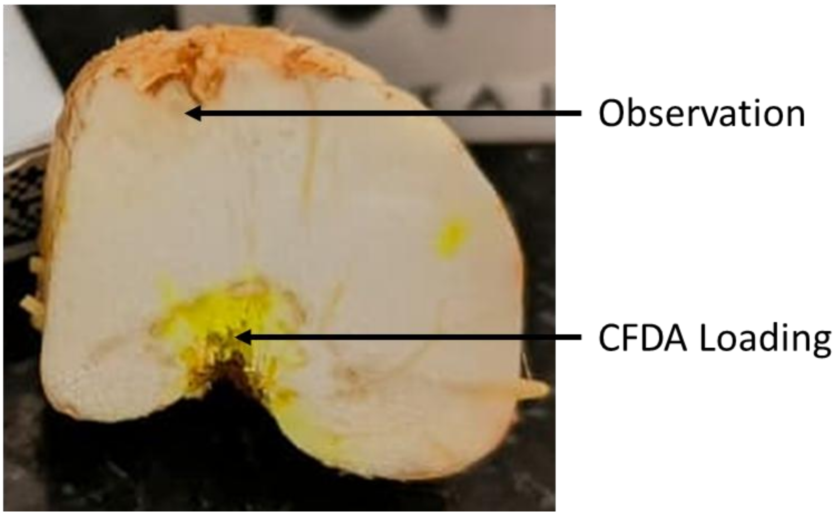


**Supplementary Figure 4.** Representative longitudinal section of a pre-incubated mother corm showing the CFDA loading region and the region selected for fluorescence observation.

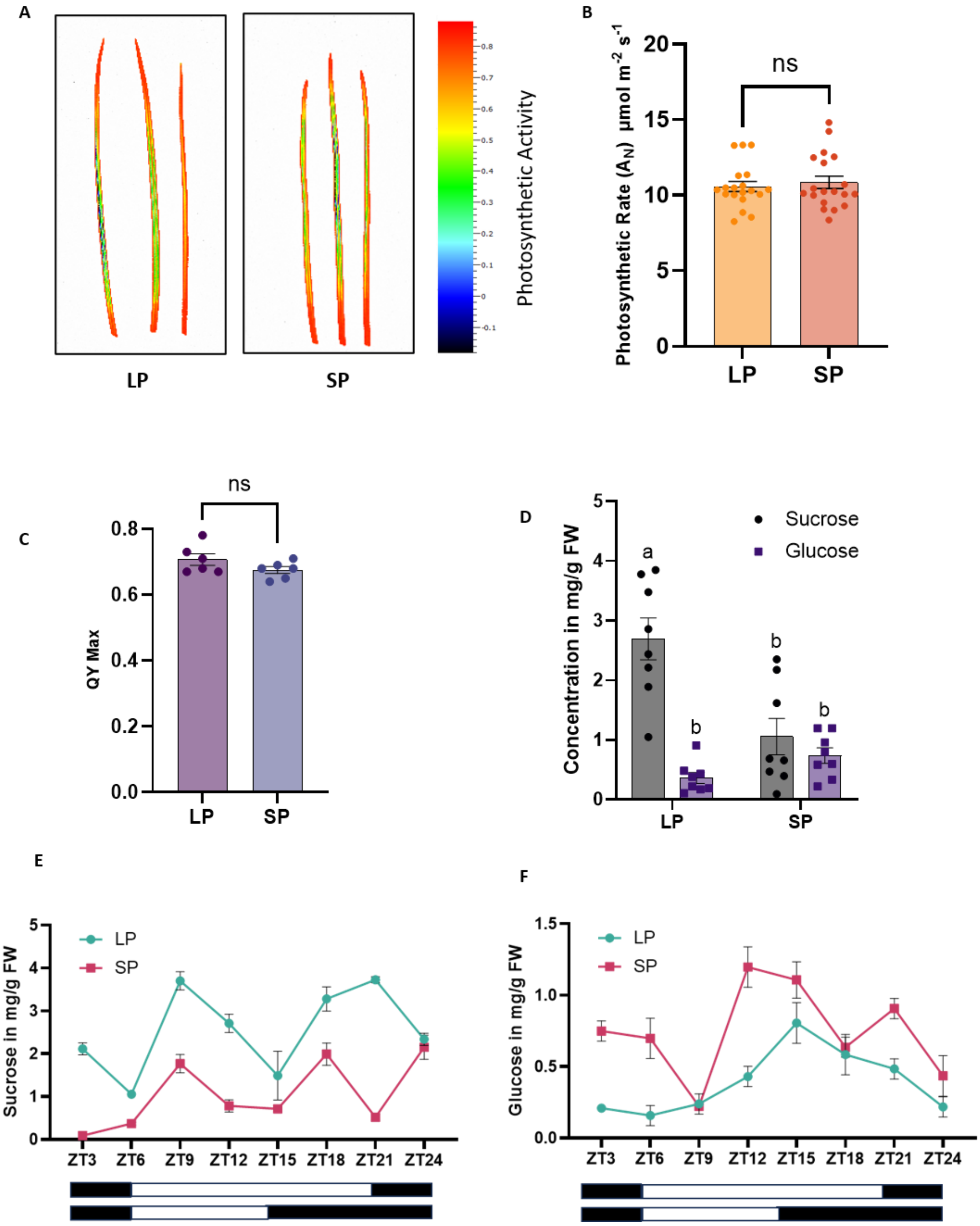


**Supplementary Figure 5. Physiological and biochemical responses of saffron plants under long photoperiod (LP) and short photoperiod (SP) conditions.** (A) Representative false-color chlorophyll fluorescence images showing Fv/Fm distribution across leaves of LP- and SP-grown plants. Color scale represents the range of Photosynthetic Activity. (B) Photosynthetic rate indicating no significant difference between LP and SP plants, suggesting stable photosynthetic performance under both conditions. (C) Q max (D) Comparison between sucrose and glucose accumulation in leaves of LD and SD grown plants. (E) Shows Diurnal Pattern of Sucrose in LP and SP leaves. (F) Shows Diurnal Pattern of Glucose in LP and SP leaves.

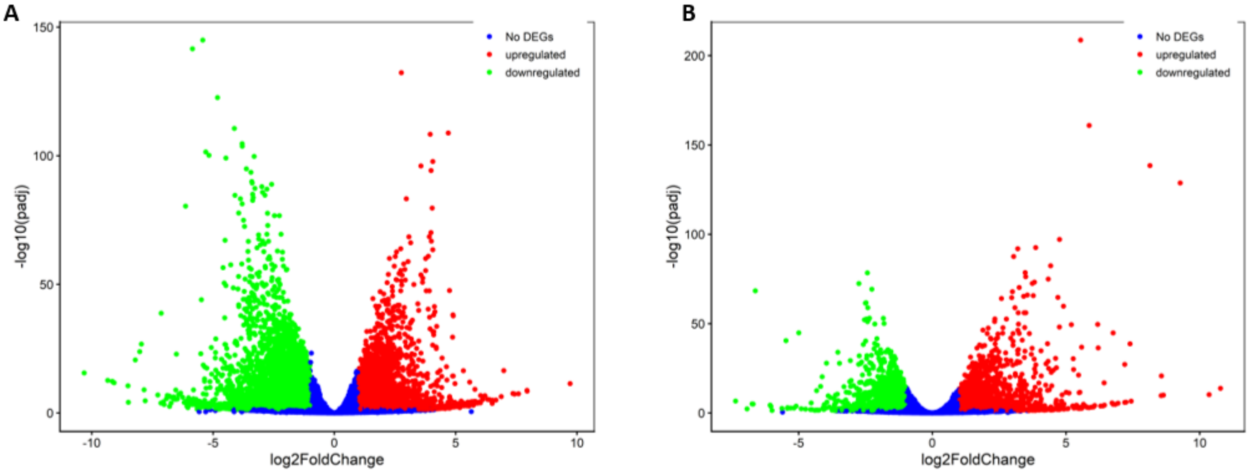


**Supplementary Figure 6.** Volcano plot representing Differentially expressed genes (A) LP Vs SP leaves (B) LP Vs SP Daughter Corm

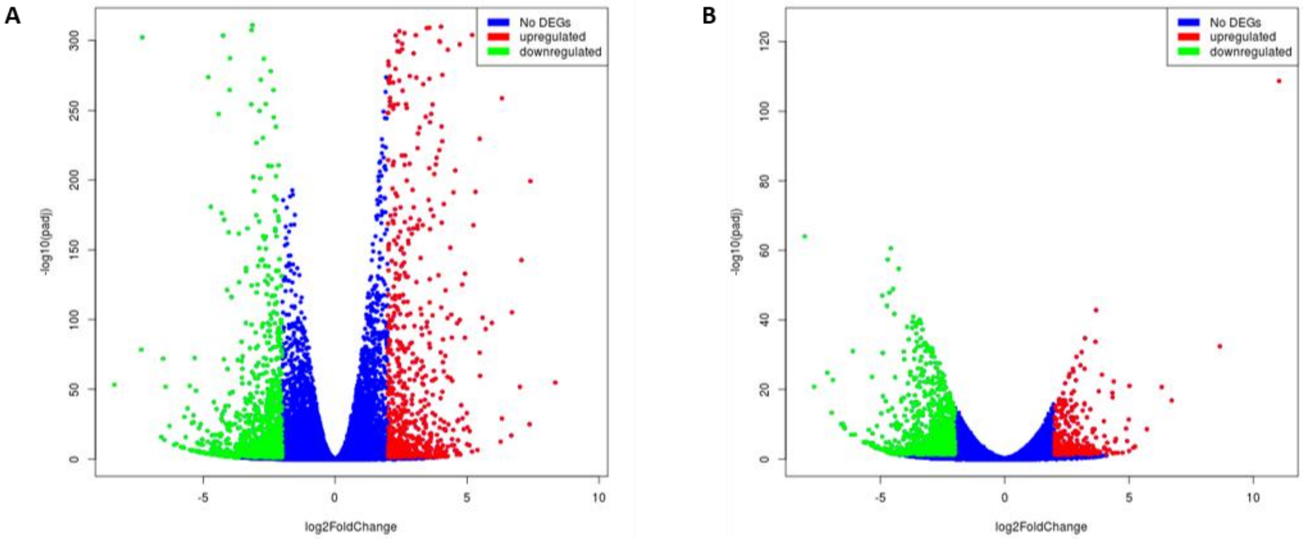


**Supplementary Figure 7.** Volcano plot representing Differentially expressed genes (A) RT Vs $4^{\circ}C$ Daughter corm (B) RT Vs $4^{\circ}C$ Mother Corm.

**A**

**B**

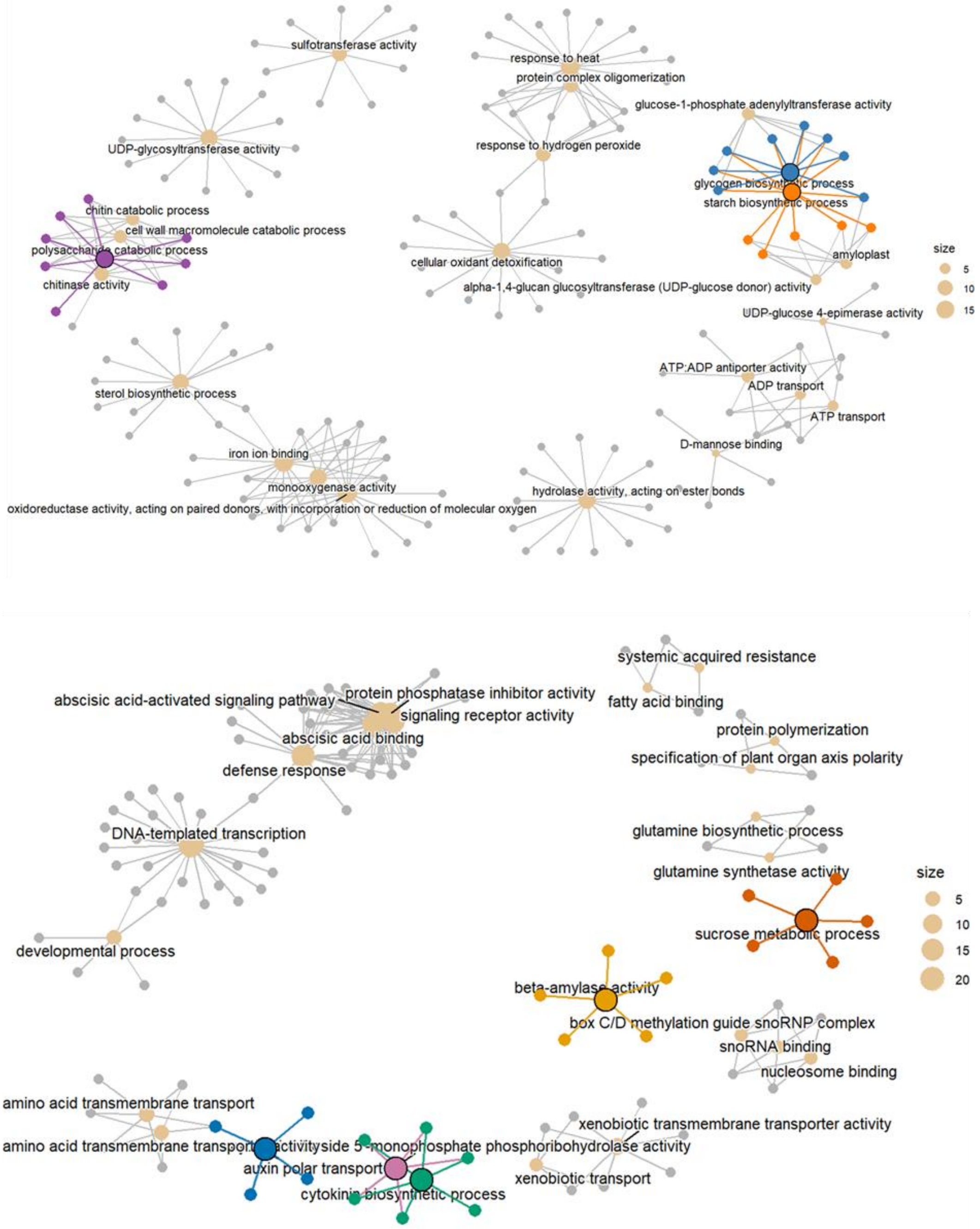


**Supplementary Figure 8. CNET plot illustrating significantly (A) upregulated genes and (B) downregulated associated with daughter corm development in saffron.** The network depicts the relationships between significantly upregulated and downregulated genes and enriched Gene Ontology (GO) categories. Coloured nodes represent selected GO terms, while genes associated with each category and their corresponding connections are shown in the same colour. The network highlights significantly upregulated functions related to starch and glycogen metabolism and polysaccharide catabolic, suggesting enhanced activity of these developmental associated processes during daughter corm development.

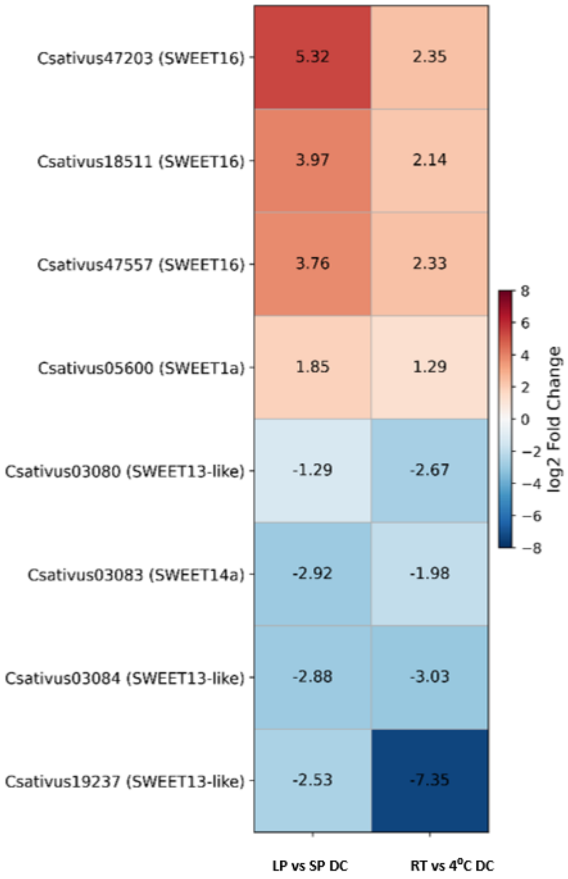


**Supplementary Figure 9.** Heatmap representing differentially expressed SWEET transporter genes in daughter corm of LP vs SP and daughter corm during growth after RT and $4^0$C incubation.

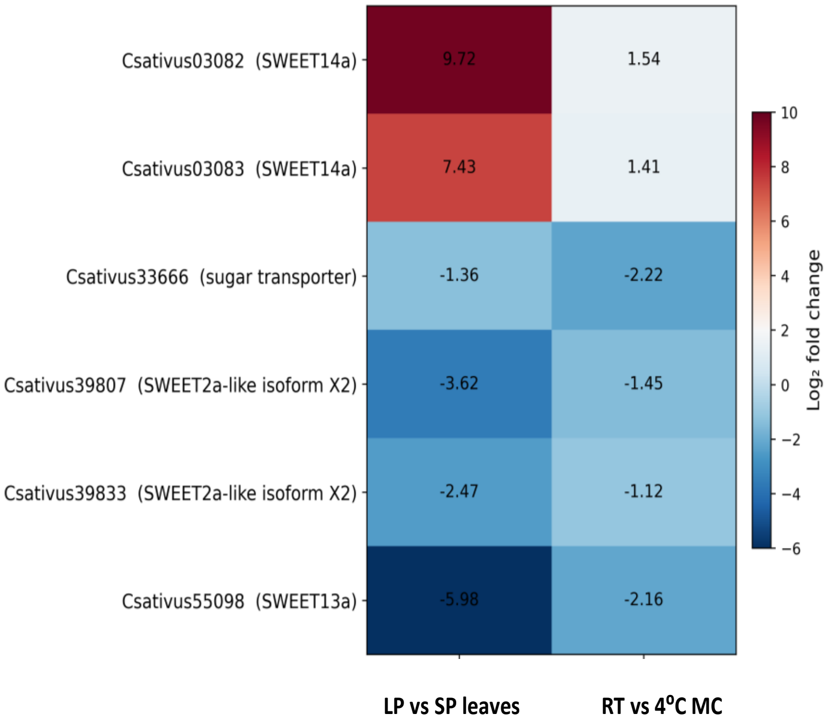


**Supplementary Figure 10.** Heatmap representing differentially expressed SWEET transporter genes in leaves of LP vs SP and Mother corm during growth after RT and $4^0C$ incubation.

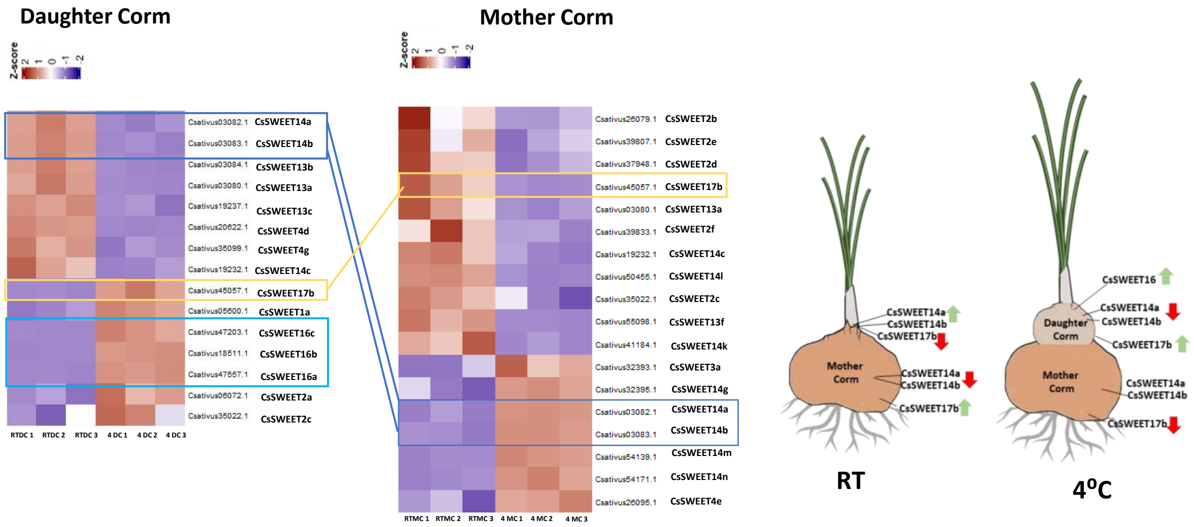


**Supplementary Figure 11.** Heatmap representing differentially expressed SWEET transporter genes in mother corm and daughter corm during growth after RT and 4ºC incubation. (A) Heatmaps showing normalized expression (Z-score) of different *Crocus sativus* SWEET (CsSWEET) transporter genes in mother and daughter corms under room temperature (RT) and cold (4°C) conditions. The comparison was designed to distinguish common versus tissue-specific SWEET transporters and to determine how temperature modulates their role in carbohydrate partitioning. (B) Schematic model summarizing the proposed sugar transport dynamics. Under cold conditions, enhanced SWEET14 expression in mother corms and SWEET16 in daughter corms likely facilitates carbon flow from source to sink tissues, while SWEET17 contributes to intracellular sugar homeostasis.

**A**

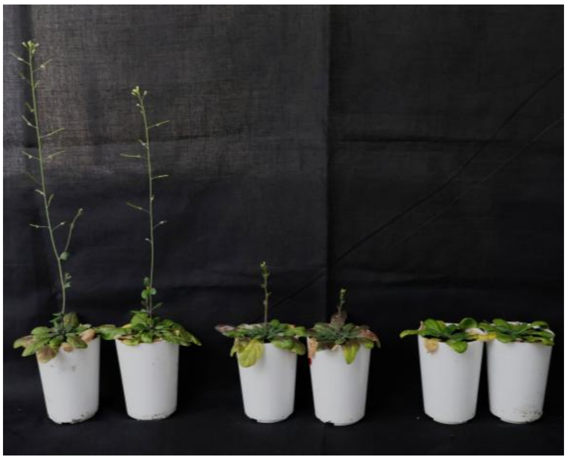

**Ler** **_CsatFT2_ OE/ _ft-1_** **_ft-1_**

**B**

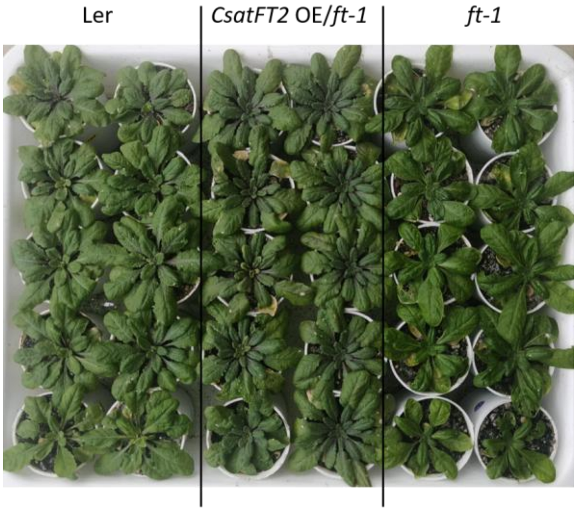


**Supplementary Figure 12.** (A) Representative phenotypes of Ler, *CsatFT2*-OE/*ft-1*, and *ft-1* plants at 55 DAP. (B) Representative phenotypes of rosette leaves of *CsatFT2*-OE/*ft-1*, and *ft-1* plants. 30DAP.

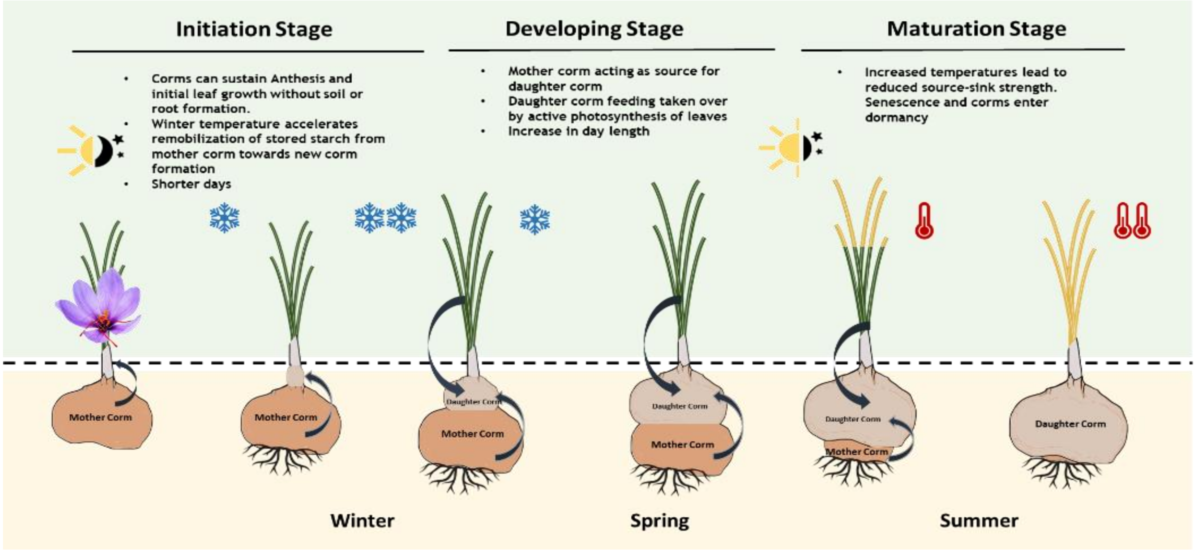


**Supplementary Figure 13. Hypothetical model illustrating the phenology of saffron and the relative contribution of two major carbon sources, photosynthetic leaves and the mother corm, throughout the seasonal growth cycle.** Arrows indicate the predominant contribution of the mother corm and leaves at different developmental stages. Following dormancy, saffron sprouts and flowers using stored reserves accumulated in the mother corm. During winter, early vegetative growth and daughter-corm development continue to be supported substantially by reserves mobilized from the mother corm. With the onset of spring, photosynthetic activity increases, and newly assimilated carbon from the leaves becomes the major source supporting continued daughter-corm growth and carbon accumulation. During summer, progressive leaf senescence and cessation of photosynthetic activity occur, while the daughter corms complete maturation and enter dormancy.

| **Supplementary Tables** | **Description** |
| --- | --- |
| Supplementary Table 1 | Primers List |
| Supplementary Table 2 | DEGs LPvsSP_in_Leaf |
| Supplementary Table 3 | DEGs LPvsSP_in_Daughter Corm |
| Supplementary Table 4 | DEGs RTvs4$^o$C_in_Daughter Corm |
| Supplementary Table 5 | DEGs RTvs4$^o$C_in_Mother Corm |
| Supplementary Table 6 | Common_DEGs_Daughter Corm |
| Supplementary Table 7 | DEGs In NOVvsMAR_in_leaves |
| Supplementary Table 8 | Accession IDs for Phylogenic tree |
